# Carotenoid ring rotation enables nonlinear feedback in cyanobacterial photoprotection

**DOI:** 10.64898/2026.12.10.770769

**Authors:** Dmitrii Zabelskii, Shu En Lee, Ravinder Kumar, Rasmus Klintrot, Giulia Lo Gerfo Morganti, Anne Creon, Sebastian Bielfeldt, Samuel L. Rose, Antoine Royant, Monika Bjelčić, Manoop Chenchiliyan, Cecilia M. Casadei, Sofia M. Kapetanaki, Michal Kepa, Probal Nag, Igor Schapiro, Thomas J. Lane, Volha U. Chukhutsina

## Abstract

Under dim light, photosynthetic organisms must use photons efficiently; bright light, however, can saturate light-harvesting machinery and cause photodamage. To balance efficiency and photoprotection, cyanobacteria employ the orange carotenoid protein (OCP), a photoreceptor that safely dissipates excess energy as heat. OCP’s response is nonlinear as a function of illumination intensity, quenching only dangerously high levels of radiation. Here, we isolate and characterize the intermediate that enables this function, OCP^Y^. In OCP^Y^, the bound carotenoid that drives photoactivation and quenching undergoes a ring rotation that produces a ∼50 nm absorption blue shift. Progression of OCP^Y^ to the quenching state is rate-limited by a thermal barrier whose height depends on which carotenoid is bound. Thus, OCP integrates light, temperature and pigment identity to set its photoprotective threshold.

## Introduction

Cyanobacteria shape our planet (*1*). Roughly 2.4 billion years ago, the emergence of oxygenic photosynthesis in their ancestors raised atmospheric O_2_ from trace levels to concentrations capable of sustaining aerobic life (*2*). Today, cyanobacteria thrive in diverse ecosystems ranging from oceans to hot springs to the Antarctic, accounting for about a tenth of global photosynthesis (*3*, *4*).

In many of these diverse environments, rapidly changing illumination conditions present a significant adaptive challenge. Under dim conditions, cyanobacteria use arrays of chromophores to convert as many solar photons as possible into useful energy, but intense sunlight can oversaturate these light-harvesting systems, driving phototoxic chemistry that damages chlorophyll, lipids and the photosystems themselves. Cyanobacteria therefore need a rapid photoprotective response that engages under bright light but does not waste photons under dim light (*5*).

In many species, the orange carotenoid protein (OCP) confers this protection (*5*). In the dark-adapted orange state (OCP^O^), OCP envelops a ketocarotenoid between its two domains: the N-terminal domain (NTD) and C-terminal domain (CTD). Photoactivation of the carotenoid initiates a multistep sequence of events that ends in the active red state, OCP^R^ (*6–13*): the carotenoid translocates over 12 Å into the NTD, the two domains separate, and OCP^R^ docks onto the phycobilisome, where it quenches excess photoexcitation and dissipates the absorbed energy as heat (*14–19*). The field has not, however, converged on a model of photoactivation that describes how OCP^O^ reaches the protective OCP^R^ state.

The central mechanistic question is how this function is regulated so that OCP activates only under bright light and does not quench valuable energy in low-light conditions. A simple explanation would be a low quantum yield. Reported values for OCP’s quantum yield are indeed small, but also inconsistent, spanning an order of magnitude from ∼0.1 to ∼1% (*6*, *8*, *15*, *20–22*). Recently, an explanation for this wide range of measured yields has emerged (*11*, *22*): OCP’s photoactivation was found to be a nonlinear function of illumination intensity. This inspired a model in which two sequential photon-absorption events drive photoactivation *via* a metastable “one-photon” intermediate. Double-pump transient absorption experiments have supported this model: in echinenone-bound OCP (OCP_ECH_), a single pulse produces no OCP^R^, whereas two pulses ∼1 s apart do (*23*). Such a nonlinear response could be biologically advantageous, as it would enable OCP to activate only when excess excitation energy needs to be dissipated and prevent quenching when photons are scarce. The structure and properties of the one-photon intermediate that enables this nonlinear feedback is therefore of significant scientific interest.

A second open question concerns the divergent behavior of OCP bound to distinct carotenoids, specifically echinenone (OCP_ECH_) and canthaxanthin (OCP_CAN_). These carotenoids differ only by a carbonyl group on the β2 ring of canthaxanthin, buried within the NTD (Fig. 1). The same double-pump transient absorption experiments reported that while OCP_CAN_ forms a “one-photon” intermediate that is spectrally indistinguishable from that of OCP_ECH_, the canthaxanthin intermediate does not require a second pulse to generate OCP^R^, but instead can progress to the product in a one-photon fashion (*23*).

**Fig. 1.**
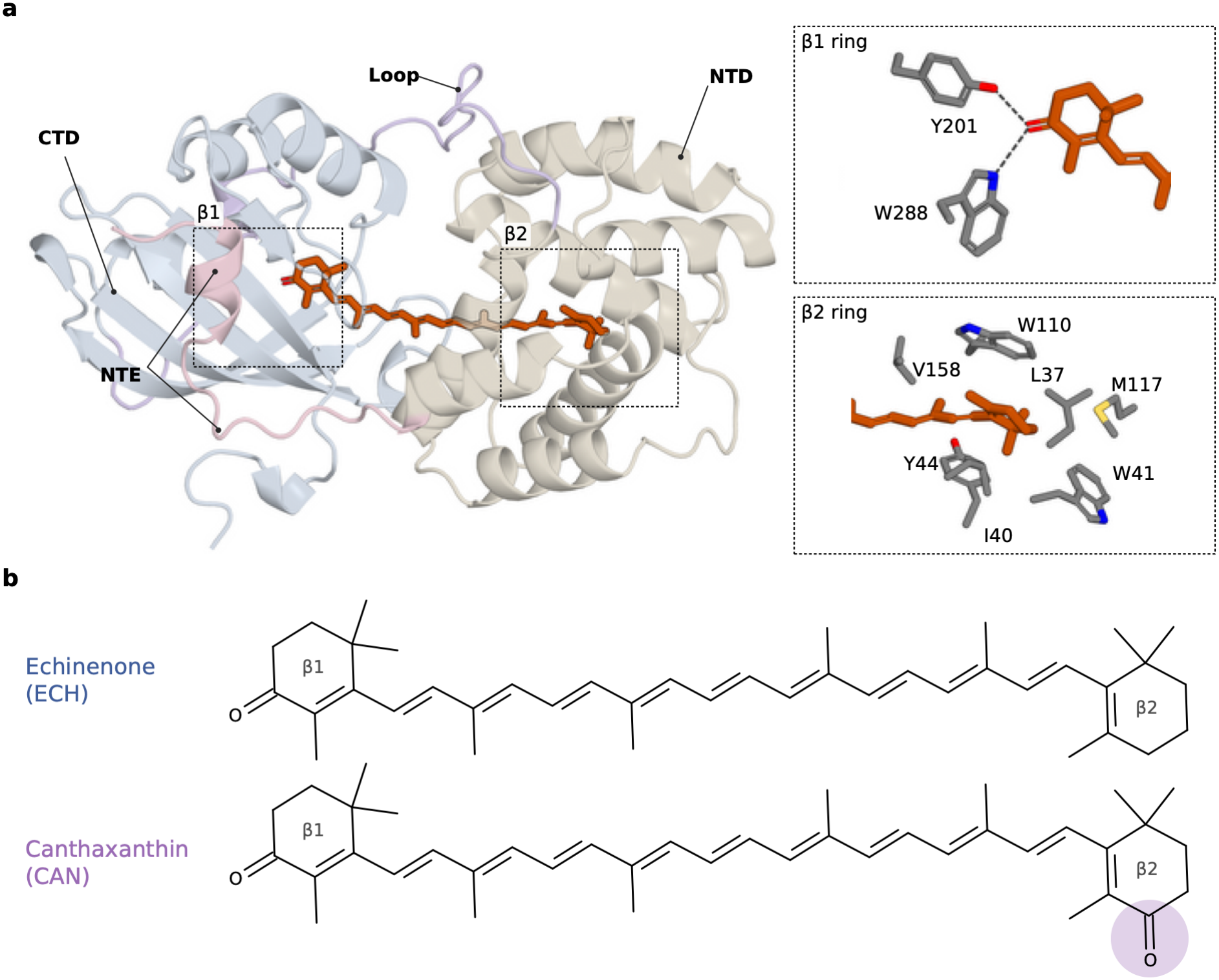
Structure of dark-adapted OCP^O^ and its ketocarotenoids echinenone and canthaxanthin. (**A**) Left, cartoon representation of OCP_ECH_ in the dark-adapted state (OCP^O^), colored by segment (key): C-terminal domain (CTD; residues 194–316), N-terminal domain (NTD; 21–161), N-terminal extension (NTE; 1–20) and interdomain loop (162–193), with echinenone shown as orange sticks. The dashed boxes highlight regions of interest, expanded to the right. (**B**) Chemical structures of echinenone (ECH) and canthaxanthin (CAN), drawn with the β1 ring at left and the β2 ring at right as in (A). The shaded circle shows the carbonyl group on the β2 ring of canthaxanthin, absent from echinenone.

The spectrum of the one-photon intermediate attracted our attention, as we previously found that under continuous illumination, cryo-cooled OCP_ECH_ and OCP_CAN_ accumulate a metastable intermediate. Because, as compared to the dark-adapted OCP^O^, this intermediate absorbs much more weakly across the 475–700 nm window we probed, we referred to it as “bleached” (OCP^B^) (*12*). The spectrum of OCP^B^ closely resembles the reported one-photon intermediate (*23*) within the spectral window common to both experiments, suggesting that the two may be the same species. This hypothesis, however, presents an apparent contradiction. In our earlier work on OCP_ECH_ and OCP_CAN_, the rate of the OCP^B^ → OCP^R^ reaction showed Arrhenius dependence as a function of temperature (*12*), indicating a thermally activated rate-limiting step. By contrast, double-pump experiments showed that in OCP_ECH_ (but not in OCP_CAN_) the reaction progressed photochemically, not thermally (*23*). This suggests that a simple assignment of OCP^B^ as the one-photon intermediate is incomplete.

Here we show that OCP^B^ and the one-photon intermediate are the same species, which we characterize spectrally and structurally. This identity reconciles two conflicting views of OCP activation, thermally controlled and photon-gated, in a single mechanism. We further show that OCP_ECH_ is more thermostable than OCP_CAN_ and propose that this difference underlies their distinct two- versus one-photon activation behavior. More broadly, our findings reveal how a single protein can encode a nonlinear, threshold-like response, a recurring principle in biological signaling.

## Results

### *In crystallo* spectroscopy reveals two distinct OCP intermediates

In anticipation of structural studies, we studied OCP_ECH_ and OCP_CAN_ microcrystals by *in crystallo* UV–Vis spectroscopy (Fig. 2 and Fig. S1) (*24*, *25*). Because the photoactivation of OCP has been reported to depend on excitation wavelength (*13*), we continuously illuminated dark-adapted single microcrystals with LEDs at six wavelengths spanning the carotenoid absorption band (405–530 nm; Fig. 2E) and followed the spectral changes. For both OCP_ECH_ and OCP_CAN_, photoconversion depends strongly on the illumination wavelength (Fig. 2, B, C, and F, and Fig. S1, A and B). Illumination at 505 nm produces a blue-shifted photoproduct with vibronic maxima at 398, 420, and 448 nm, a ∼50 nm absorbance blue shift from OCP^O^ (Fig. 2C). By contrast, 405 nm illumination bleaches the OCP^O^ absorption band and produces a near-UV band at ∼315 nm, with no substantial accumulation of the blue-shifted species (Fig. 2B). Intermediate wavelengths give intermediate photoproduct distributions, which are stable in the dark (Fig. S2).

**Fig. 2.**
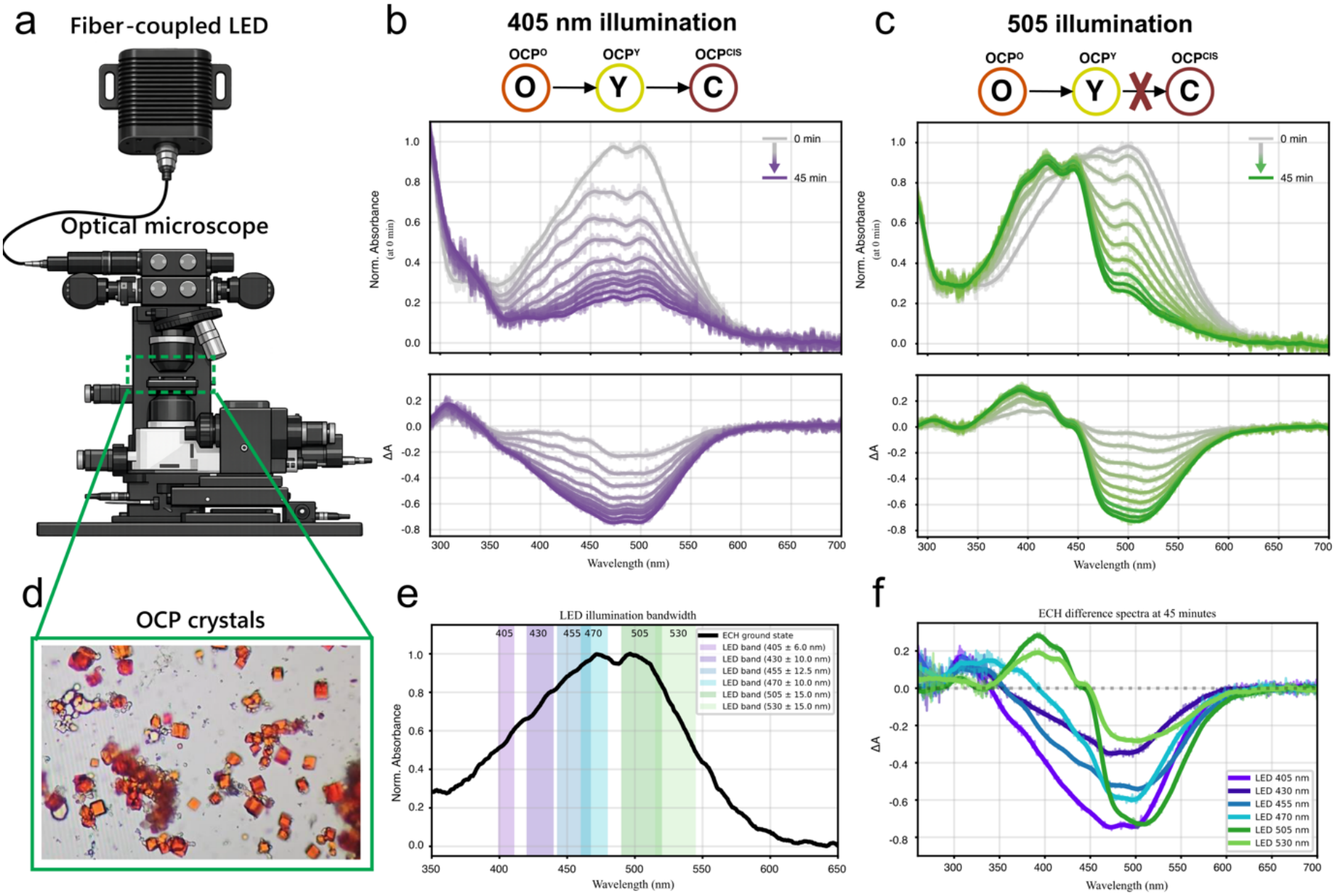
Absorbance spectra of OCP_ECH_ crystals under continuous LED illumination at six wavelengths demonstrate wavelength-dependent photochemistry. (**A**) Optical setup employed: a fiber-coupled LED is coupled to the optical microscope for illumination of the sample during spectroscopic measurement. (**B** and **C**) Absorbance spectra (top) and difference spectra relative to the spectrum before illumination (bottom) of OCP_ECH_ crystals from 0 to 45 min of illumination with the (B) 405 nm and (C) 505 nm LEDs, normalized to the maximum of the 0 min spectrum. (**D**) OCP_ECH_ crystals used for the spectroscopic measurements. (**E**) Emission bands of the LEDs centered at 405, 430, 455, 470, 505 and 530 nm (shaded; bandwidths in key) overlaid on the absorbance spectrum of dark-adapted OCP_ECH_. (**F**) Normalized difference spectra after 45 min of illumination with each LED, relative to the corresponding 0 min spectrum. One crystal per LED wavelength; each spectrum is the mean of five acquisitions (Supplementary Text).

To resolve the underlying states and their temporal evolution, we decomposed the spectral time series into a linear combination of basis spectra and associated populations using non-negative matrix factorization (*26*). To explain the spectral evolution, which was similar for both OCP_ECH_ and OCP_CAN_, three components were required: (i) OCP^O^, (ii) a blue-shifted intermediate defined by absorption maxima at 398, 420 and 448 nm, and (iii) a final bleached state (Fig. 3B and Figs. S1C and S3). We refer to the blue-shifted intermediate as OCP^Y^, as it appears yellow to the eye. The final state resembles a strongly bleached OCP^O^ with increased absorbance near 315 nm (Fig. 2B), characteristic of *cis*-configured carotenoids (*27*, *28*), which we tentatively denote as OCP^cis^, although the data do not identify a specific *cis* configuration (see Supplementary Text, Fig. S5) (*21*, *29*). No OCP^R^ was observed in our experiments on crystals.

**Fig. 3.**
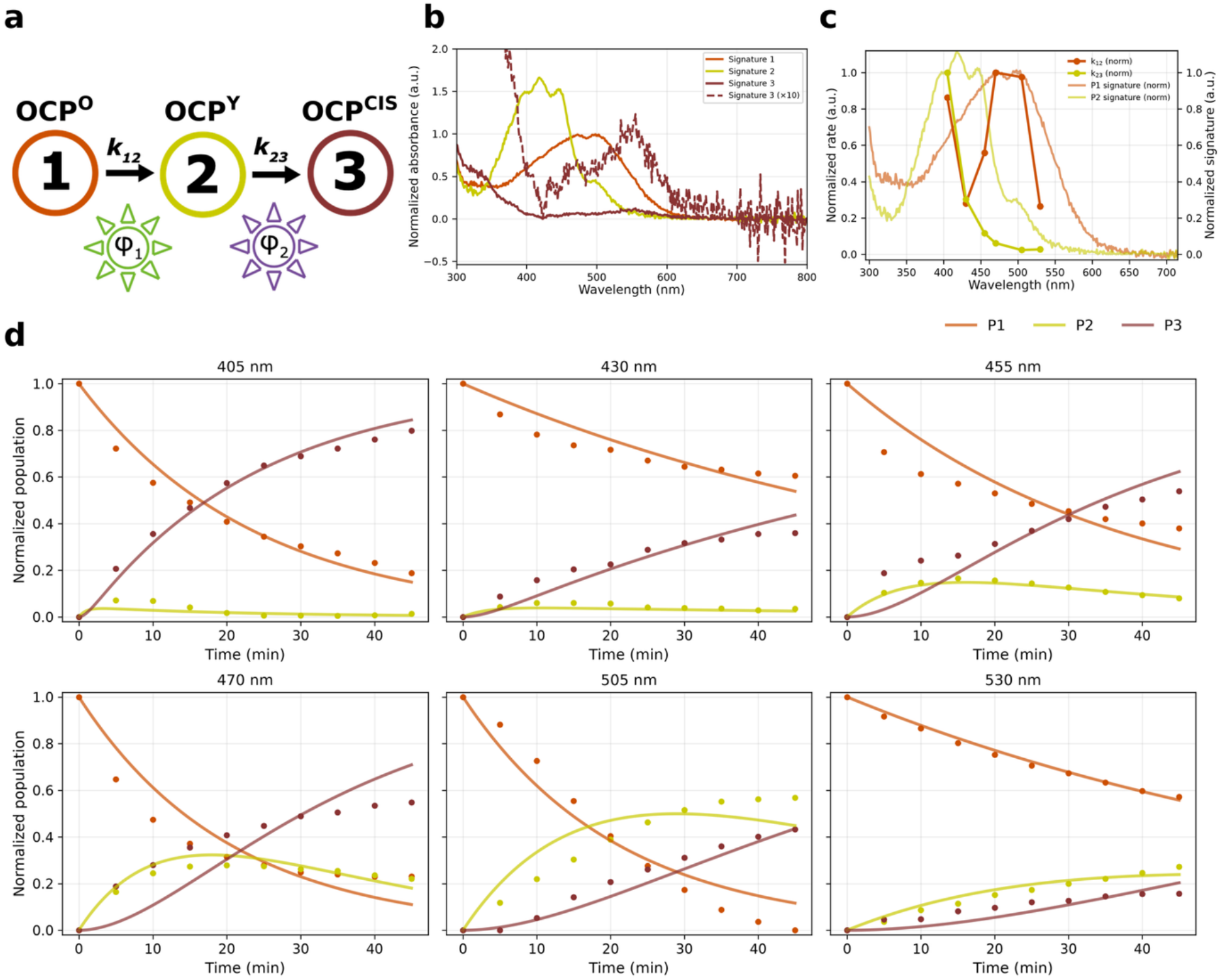
Three spectral components describe the evolution of illuminated OCP_ECH_ crystals. (**A**) Proposed sequential model: OCP^O^ → OCP^Y^ → OCP^cis^ with rates *k*_12_ and *k*_23_, respectively; φ_1_ and φ_2_ indicate the proposed photochemical steps. (**B**) The spectra from MCR-ALS decomposition of the six illumination series in which the wavelength varied. Signature 1 is fixed to the mean dark spectrum, while signatures 2 and 3 are fit and represent inferred states; linear combinations of all three states with the respective populations in (D) fit the original spectra (see Fig. S3 for fits). The dashed signature 3 is scaled by 10× for clarity. (**C**) Effective rate constants *k*_12_ and *k*_23_ (points joined by solid lines; six LEDs) overlaid on the normalized signature 1 (OCP^O^) and signature 2 (OCP^Y^) spectra. (**D**) MCR-ALS population coefficients (points) and fits of the sequential model (lines) as a function of illumination wavelength and duration.

### OCP^Y^ is a photon-gated intermediate

OCP^Y^ accumulates in crystals illuminated at wavelengths absorbed strongly by OCP^O^ but weakly by OCP^Y^ itself (∼470 nm and longer; Fig. 3B and Fig. S3). When the illumination overlaps its absorption spectrum, OCP^Y^ does not accumulate but instead progresses to OCP^cis^ (Fig. 3 and Fig. S1). This suggests a sequential model, OCP^O^ → OCP^Y^ → OCP^cis^, in which both reactions are photochemical (Fig. 3A). Indeed, in crystals first illuminated at 505 nm, OCP^Y^ accumulates; swapping the wavelength to 405 nm results in a loss of OCP^Y^ and increase in OCP^cis^ (Fig. S6). However, the simple sequential model OCP^O^ → OCP^Y^ → OCP^cis^ in which both reactions are first order in reactant and photon flux does not quantitatively explain the observed spectra (Fig. 3D), suggesting that this simple irreversible model is incomplete (Supplementary Text). Our data do not uniquely support a specific, more complex model involving reversible photoreactions or branching pathways, but cannot rule out such models either.

Our data do definitively establish that both OCP^Y^ and OCP^cis^ can be produced photochemically. Further, as OCP^Y^ is spectrally consistent with the on-pathway one-photon intermediate reported in the double-pump transient absorption studies of Niziński *et al.* (*23*), we hypothesized that OCP^Y^ is in fact this one-photon intermediate.

### OCP^Y^ accumulates at subzero temperatures in solution and in crystals

To further test whether OCP^Y^ and OCP^B^ are the same species, we repeated our cryo-trapping experiment (*12*) while probing a wider spectral range. OCP_ECH_ in buffer containing 50% glycerol was cooled to 250 K and illuminated at 405 nm. After 49 h, the maximum duration over which the cryostat employed could maintain vacuum, the spectrum showed a ∼50 nm blue shift from OCP^O^ and vibronic peaks at 398, 420, and 448 nm (Fig. 4, A and C), the hallmark of OCP^Y^, strongly suggesting that OCP^B^ is in fact identical to OCP^Y^. A minor band at 550 nm, assigned to OCP^R^, indicates that cryo-trapping slows but does not prevent progression to OCP^R^; above 250 K, OCP^R^ dominates and no appreciable OCP^Y^ is trapped (Fig. S7). OCP_ECH_ crystals illuminated at the same wavelength and temperature (250 K, 405 nm, 110 min) gave a similar OCP^Y^ spectrum (Fig. 4, B, D, and E). We therefore studied OCP^Y^ by crystallography, enriching it by cryo-trapping and alternatively by wavelength selection.

**Fig. 4.**
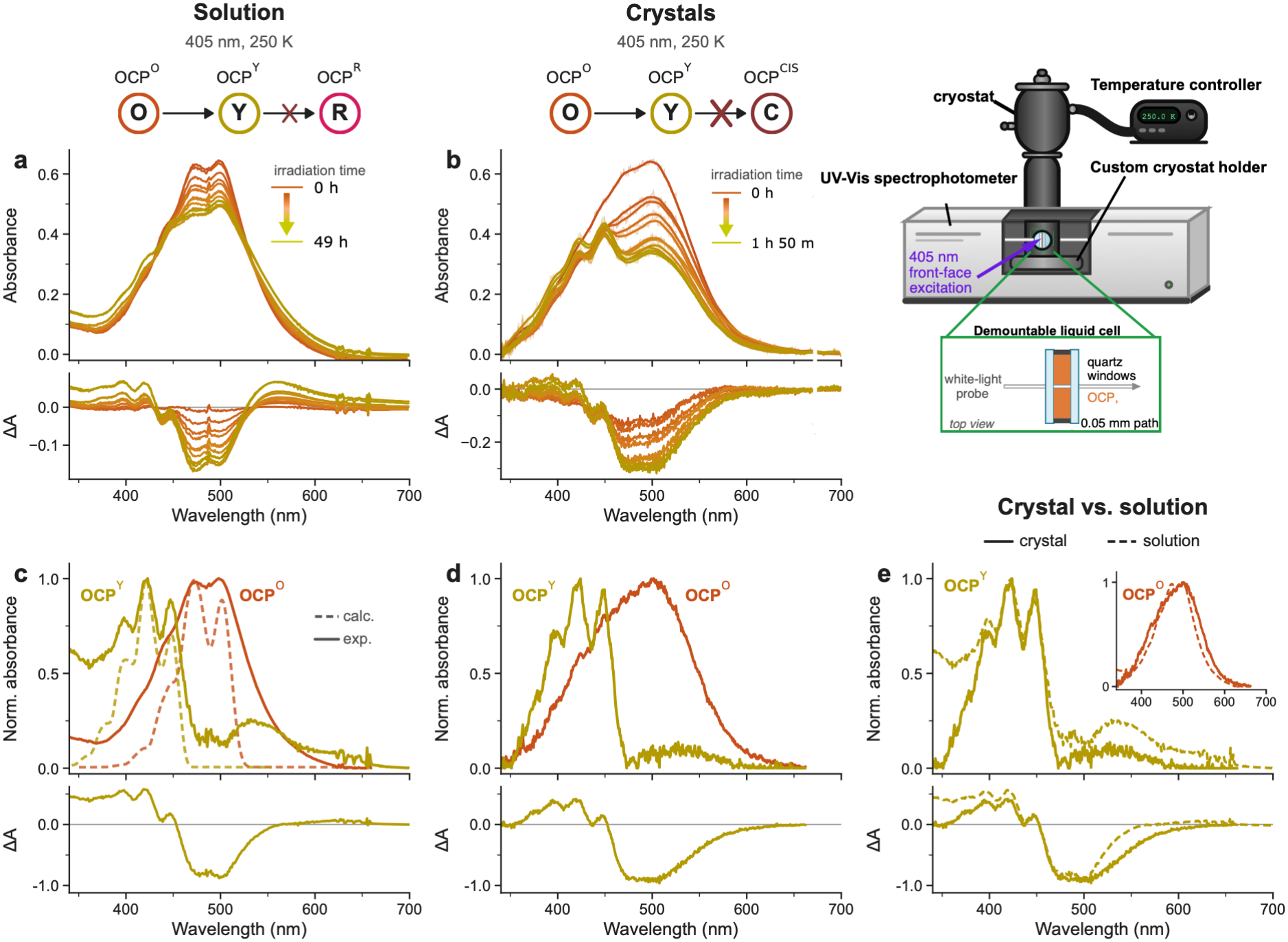
OCP^Y^ can be cryo-trapped during 405 nm illumination at 250 K in both solution and in crystals. Top, reaction schemes for solution (250 K, left) and crystals (250 K, right): OCP^O^ (1), OCP^Y^ (2), OCP^R^ (R; solution) and OCP^cis^ (3; crystals); crosses mark the step from OCP^Y^ (small, partial block; large, complete block). (**A**) Absorption spectra (top) and difference spectra relative to the dark spectrum (ΔA, bottom) of OCP_ECH_ in solution at 250 K after 0 min to 49 h of 405 nm illumination. (**B**) As in (A), for OCP_ECH_ crystals at 250 K after 0–110 min of illumination; recorded from 340 nm. (**C** and **D**) OCP^O^ and OCP^Y^ spectra from non-negative matrix factorization (NMF) (*26*) of the series in (A) and (B), respectively, each normalized to its maximum. Panel (C) includes an overlay of TDDFT absorption spectra of OCP^O^ and OCP^Y^ (Supplementary Text). (**E**) OCP^Y^ spectra from (C) (dashed, solution) and (D) (solid, crystals), each normalized to its maximum; below, the difference spectra from (C) and (D); inset, the corresponding OCP^O^ spectra. In (A) through (D), faint lines are unsmoothed data and solid lines are smoothed by a Savitzky–Golay filter.

### The carotenoid β1 ring is rotated in OCP^Y^

Because OCP crystals are optically dense, we determined the structure of OCP^Y^ by serial crystallography using ∼10 µm microcrystals. OCP^Y^ was accumulated by two independent approaches: illumination with 405 nm at 250 K, or with 520 nm at room temperature (RT; 293 K). Then, the presence of OCP^Y^ was confirmed by UV–Vis absorption spectroscopy (Fig. S4A) and serial synchrotron crystallography data were collected (*30*). Photoconversion remained incomplete, and we therefore determined structures of OCP_ECH_^Y^ by refining against extrapolated amplitudes (Fig. S8 and Table S1), from which we estimated OCP^Y^ occupancies of 18% and 22% respectively (Fig. S8, C and D).

Both cryo-trapping and wavelength selection produced nearly identical light-induced difference electron density (Fig. S9), confirming that they generate the same intermediate. In both datasets, the β1 ring of the carotenoid is clearly displaced by ∼8 Å in the direction of the NTD, implying that hydrogen bonds between the carotenoid keto oxygen and Tyr201/Trp288 are broken (Fig. 5, A and C). The surrounding protein scaffold remains largely unmodified, although Met284 and Cys245 reorient to accommodate the displaced β1 ring (Fig. 5B).

**Fig. 5.**
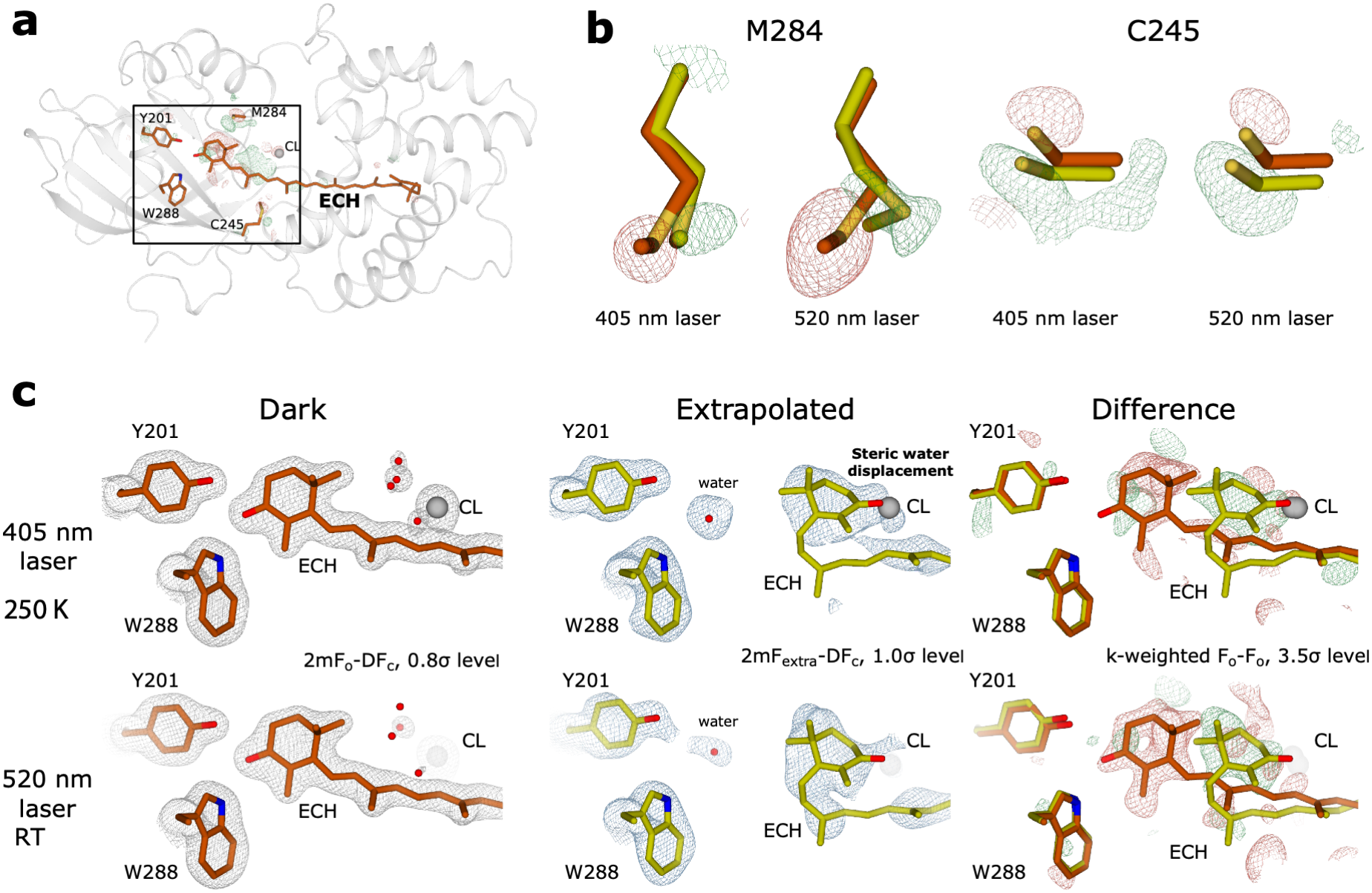
Crystallographic data collected on OCP^Y^ are consistent with β1 ring rotation and polyene backbone isomerization. Dark-state (OCP^O^) models are shown in orange and light-state (OCP^Y^) models in yellow. (**A**) OCP (gray) with echinenone (ECH) and *k*-weighted isomorphous *F*_o_ − *F*_o_ difference density between illuminated and dark states (±3.5 σ; green, positive; red, negative). The rectangle marks the region shown in (C). (**B**) Met284 (M284) and Cys245 (C245) in the dark and light-state models with *k*-weighted *F*_o_ − *F*_o_ difference density (±3.5 σ) after 405 nm and 520 nm illumination. (**C**) Carotenoid pocket (Tyr201, Trp288, ECH, a chloride ion and water molecules) for the 405 nm (250 K, top) and 520 nm (RT, bottom) datasets. Left, 2m*F*_o_ − D*F*_c_ density (gray, 0.8 σ) with the dark model; middle, extrapolated 2m*F*_extr_ − D*F*_c_ density (blue, 1.0 σ) with the light-state model; right, *k*-weighted *F*_o_ − *F*_o_ difference density (±3.5 σ) with both models superimposed.

We refined a model of OCP^Y^ for the two datasets against extrapolated structure factors. Polder omit maps support an intact but rotated carotenoid in both extrapolated structures (Fig. S10). However, the density for the polyene chain next to the β1 ring is ambiguous; the model is therefore consistent with but not definitively determined by the density. In our model, the carotenoid three consecutive bonds next to the β1 ring have isomerized: the C6–C7 and C8–C9 single bonds from s-*trans* to s-*cis*, and the C7=C8 double bond from *trans* to *cis*. This leaves the β1 ring in a twisted s-*cis* conformation, in which it contributes less to the effective conjugation length, consistent with the ∼50 nm blue shift of OCP^Y^ (Figs. 3B and 4).

While well-established photoisomerization mechanisms such as the hula twist can induce a paired isomerization of adjacent single and double bonds (*31*, *32*), no established single-step mechanism induces the three-bond isomerization required to reach our proposed OCP^Y^ model from the OCP^O^ state. Photoisomerization followed by thermal isomerization, however, could result in the conversion of three *trans* to three *cis* isomers.

For OCP_CAN_, a lower OCP^Y^ occupancy precluded reliable extrapolated refinement. The light-dark isomorphous difference maps, however, closely resemble those of OCP_ECH_^Y^, including the negative density at the β1 ring and positive density near the C7=C8 double bond (Fig. S9), supporting a comparable β1-ring rearrangement.

### OCP^cis^ exhibits arrested domain separation

Finally, we characterized crystals enriched in OCP^cis^ by continuous 405 nm illumination at RT. After 1 hour of illumination the distribution of c-axis lengths becomes bimodal, with two lattice populations centered at 90.2 and 89.6 Å (Fig. S11A), which we analyzed separately (Supplementary Text). The long-c population exhibits difference density at the β1 ring, Met284 and Cys245 that resembles the OCP^Y^ signature but with lower amplitude and contains a negative feature at the central C15=C15′ double bond that is absent from both OCP^Y^ maps (Fig. S11, D and E). In the short-c population, the CTD exhibits a rigid-body translation away from the NTD, consistent with early stages of domain separation, while no change at the carotenoid is detectable (Fig. S11, B and D). Domain-level changes of this kind have been reported previously in illuminated OCP crystals (*10*, *33*). We assign the long-c population to residual OCP^Y^ population and this domain separation to the spectral state we previously described as OCP^cis^, though we cannot definitively assign a *cis* isomer crystallographically. OCP^cis^ likely represents an early intermediate in the domain separation process trapped by the crystal lattice, and whether it is populated in solution remains unknown.

### Ring rotation accounts for the blue shift of OCP^Y^

We used multiscale simulations to test whether our proposed structural model of OCP^Y^ was consistent with the observed OCP^Y^ UV–Vis spectrum. Specifically, we computed vibrationally-resolved electronic absorption spectra for the models of OCP_ECH_^O^ and OCP_ECH_^Y^ using time-dependent density functional theory (TDDFT) as part of a hybrid quantum mechanics/molecular mechanics (QM/MM) method (Supplementary Text, Fig. S12A). The calculations reproduce the observed spectral changes: the vertical absorption of OCP^Y^ is shifted to shorter wavelengths by 0.29 eV (54 nm) relative to OCP^O^ (Fig. 4, Fig. S13, Supplementary Text).

To identify the origin of this blue shift, we performed a series of systematic calculations in which molecular interactions were systematically eliminated one-by-one (Figs. S12 and S14; Table S2). Our leading candidates for the cause of the blue shift were first the disrupted conjugation of the carotenoid’s polyene chain and second the elimination of the hydrogen-bonding interactions between residues Y201 and W288 and the carotenoid β1 carbonyl. These hydrogen bonds have been proposed to dictate OCP’s photoactivation mechanism and the corresponding spectral response (*34*). Removing the protein environment and calculating the vertical excitation of echinenone in the gas phase showed that the weaker conjugation of the rotated carotenoid alone accounts for 0.16 eV out of 0.29 eV total (Table S2). Mutating Y201 and W288 to phenylalanine, thereby eliminating the hydrogen bonding interactions, produces a blue shift of 0.10 eV in the double mutant (Table S2). However, the isomerization of ECH in OCP^Y^ brings the β1 carbonyl closer to R155, allowing a new hydrogen bond to form, inducing a 0.07 eV compensatory red shift, for a net hydrogen-bonding contribution of 0.03 eV (Table S2). Combined, conjugation disruption and hydrogen-bond breaking account for only 0.19 eV out of the 0.29 eV total.

Therefore, we turned to other interactions that could account for the remaining spectral shift (∼0.10 eV). OCP binds a chloride ion with unknown function in the vicinity of the bound carotenoid (Fig. 5C and Fig. S14; Table S3). Although the chloride is nearly stationary during the OCP^O^ → OCP^Y^ transition, the displacement of the β1 ring changes its position relative to the carotenoid (Fig. 5C and Fig. S14). Simulations in which the chloride is replaced by a water molecule red-shift the computed absorption by 0.20 eV for OCP^O^ and 0.25 eV for OCP^Y^ (Table S2), contributing a net blue shift of 0.05 eV in OCP^Y^, collectively accounting for 0.24 eV. The remaining 0.05 eV is attributed to the changes in interactions of the carotenoid with the rest of the protein environment. Although the residues surrounding the carotenoid undergo only minor motions in OCP^O^ and OCP^Y^, the structural rearrangement during photoactivation changes their position relative to the chromophore and therefore their electrostatic interactions with it.

### The β2 carbonyl tunes the thermal stability of OCP

The double-pump spectroscopy experiments of Niziński *et al.* (*23*) suggest that OCP_ECH_ requires two sequential photons for photoactivation, while OCP_CAN_ only requires one. Because our crystallographic data for OCP^Y^ and OCP^cis^ do not show a clear structural difference between proteins functionalized with echinenone and canthaxanthin, differences in the existence or nature of these states between OCP_ECH_ and OCP_CAN_ cannot account for this divergent behavior.

Canthaxanthin and echinenone differ by a single carbonyl group, located on the ketocarotenoid’s β2 ring that is buried in a hydrophobic pocket within the NTD when bound to OCP (Fig. 1, A and B). The carotenoid motions we observed in OCP^Y^ are confined to the β1 ring, suggesting that the β2 carbonyl is not directly involved in formation of the OCP^Y^ state. We therefore reasoned that the divergence between OCP_ECH_ and OCP_CAN_ might not be photochemical, but thermodynamic: a polar carbonyl in this hydrophobic pocket could destabilize OCP_CAN_ relative to OCP_ECH_ across all the states in which the β2 carbonyl is buried in the NTD, including OCP^O^, OCP^Y^, and OCP^cis^.

To test this hypothesis, we conducted temperature-dependent UV-Vis measurements on both OCP_ECH_^O^ and OCP_CAN_^O^ samples as they were heated from 20 °C to 65 °C in 1 °C steps (Fig. S15). OCP_CAN_ melts at 37.9 °C to form a species that absorbs strongly in the 520–560 nm region that is spectrally consistent with OCP^R^. A second transition at 61.6 °C can be assigned to protein denaturation, with the final spectrum consistent with free canthaxanthin along with light scatter due to precipitated protein (*35*). OCP_ECH_^O^, by contrast, is stable up to 55.0 °C, at which the protein melts directly to a genuine OCP^R^ spectrum. At 56.2 °C, OCP_ECH_ shows strong signals consistent with free echinenone and light scattering, which we attribute to precipitated protein.

OCP_ECH_^O^, lacking a buried carbonyl group, is 17.1 °C more thermostable than OCP_CAN_^O^. In turn, the OCP^R^ state, in which the carbonyl is solvent-exposed (*18*), flips this thermostability order, with OCP_ECH_^R^ 5.4 °C less stable than OCP_CAN_^R^. Together, these results show that the β2 carbonyl of canthaxanthin tunes the relative stability of the two end states in opposite directions. It destabilizes OCP^O^, where it is buried in the hydrophobic NTD pocket, while stabilizing OCP^R^, where it is solvent-exposed. This shifts the free-energy landscape toward OCP^R^ and may lower the barrier for the NTD rearrangement that accompanies carotenoid translocation. It is notable that in both systems, OCP^R^ can be formed thermally, without photon absorption.

## Discussion

Combined, our results demonstrate the formation of OCP^Y^, a photoactive intermediate characterized by a displaced β1 ring, a twisted carotenoid backbone, hydrogen-bond rupture, and a blue-shifted spectrum with resolved vibronic structure. This intermediate is structurally similar in both OCP_ECH_ and OCP_CAN_. Because OCP^Y^ is photoactive, populated in both OCP_ECH_ and OCP_CAN_, and matches the Niziński *et al.*’s published spectral signature, we propose that OCP^Y^ is Niziński’s one-photon intermediate (*23*).

Niziński’s double-pump transient absorption experiments demonstrated that OCP_ECH_ required two sequential photochemical steps to fully activate to OCP^R^, while OCP_CAN_ required only one. It is therefore surprising that, if OCP^Y^ is the one-photon intermediate, OCP_ECH_^Y^ and OCP_CAN_^Y^ are structurally and spectroscopically nearly identical. Moreover, OCP_CAN_ seems to follow a two-photon process *in crystallo*, requiring a second photon to terminate in OCP^cis^ (Fig. S1). Inspired by the fact that OCP^Y^ can be cryo-trapped, we realized that these observations can be reconciled if both proteins share one pathway in which the OCP^Y^ → OCP^R^ reaction is rate-limited by a thermal barrier whose height depends on the carotenoid identity.

Our structural and thermal melt data support this model. They show that the β2 carbonyl present in canthaxanthin destabilizes OCP^O^ but stabilizes OCP^R^. This carbonyl remains buried in OCP^Y^ and becomes exposed only in OCP^R^. Therefore, we anticipate a lower thermal barrier for the OCP^Y^ → OCP^R^ transition would be expected for OCP_CAN_ as compared to OCP_ECH_, and that at intermediate temperature, OCP_CAN_, could proceed thermally from OCP^Y^, whereas in OCP_ECH_ it may require a second photon.

Once this barrier is crossed, we speculate that a solution-phase analog of OCP^cis^ is formed. This *cis* configuration is unstable, and eventually the CTD separates from the NTD producing OCP^R^. *In crystallo*, full domain separation process to form OCP^R^ is inhibited by the lattice.

A related mechanism was recently resolved crystallographically in neorhodopsin, where isomerization of the C7=C8 double bond is accompanied by s-*trans*-to-s-*cis* isomerization of the adjacent C6–C7 single bond, flipping the polyene chain and displacing the β-ionone ring. Thus, light-induced structural changes originate at the ring end of the chromophore rather than at the Schiff base (*36*). As in OCP, this multibond rearrangement near the ring end proceeds with low quantum yield, suggesting that ring-initiated conformational change represents a shared, albeit inefficient, mechanism by which polyene chromophores convert light into protein motion.

Our results thus trace how a single photon absorbed by the carotenoid is converted into the domain separation that switches on photoprotection in cyanobacteria. Because the first step, a twist at the ring end of the polyene, is shared with retinal proteins such as neorhodopsin, this may be a common strategy by which polyene chromophores turn light into protein motion. By making its second step sensitive to both light and temperature, OCP integrates two environmental inputs, which may help explain how a single protein can protect photosynthesis across environments spanning polar ice to hot springs.

## Materials and Methods

Materials and Methods are described in detail in the Supplementary Materials.

## Acknowledgments

We acknowledge MAX IV Laboratory for time on the MicroMAX beamline under proposals 20240701, 20240933, 20250914, 20250915, 20251051 and 20251850. We thank Thomas Ursby, Jie Nan, Dean Lang, Mirko Milas, Oskar Aurelius and the wider MicroMAX team for their support in preparing and carrying out the serial data collections. The ruby-fluorescence temperature calibration and the initial laser illumination setup were developed by M.K. during a research stay at MAX IV. The laser delivery setups for subsequent beamtimes at MicroMAX were prepared by M.C. and S.M.K.

We thank the European Synchrotron Radiation Facility for the provision of beamtime under proposal MX-2649 (2 April 2025) on beamline ID23-2, and for access to the icOS Lab through proposals MX-2630 and MX-2741, and Sylvain Engilberge, Daniele de Sanctis and the icOS Lab team for their support with the TR-*ic*OS setup. The *ic*OS Lab is also a platform of the Grenoble Instruct-ERIC center (ISBG; UAR 3518 CNRS–CEA–UGA–EMBL) within the Grenoble Partnership for Structural Biology (PSB).

## Funding

Dutch Research Council (NWO) grants 015.022.010 and OCENW.XS25.2.146 (V.U.C.)

Helmholtz Young Investigator Group award (T.J.L.)

Swiss National Science Foundation Scientific Exchanges grant 222470 (M.K.)

Deutsche Forschungsgemeinschaft (DFG), Germany’s Excellence Strategy EXC-2033-390677874 RESOLV (I.S.)

German Israel Foundation GIF NEXUS grant I-1560-207.9/2023 (I.S.)

Volkswagen Foundation Pioneering Research grant 0071440-00 (I.S.)

Human Frontier Science Program grant RGP019/2024 (I.S.)

Swedish Research Council contract 2018-07152, Swedish Governmental Agency for Innovation Systems contract 2018-04969 and Formas contract 2019-02496 (MAX IV Laboratory)

Novo Nordisk Foundation grant NNF17CC0030666 (MicroMAX)

FRISBI grant ANR-10-INBS-0005-02 and GRAL, financed within the University Grenoble Alpes graduate school (Écoles Universitaires de Recherche) CBH–EUR–GS, grant ANR-17-EURE-0003 (icOS Lab, ISBG)

## Author contributions

Note on initials: R.Kl. = Rasmus Klintrot and R.Ku. = Ravinder Kumar.

Conceptualization: V.U.C.

Methodology: V.U.C., T.J.L., D.Z., S.B. and A.R.

Software: S.B. and T.J.L. (xtr-estimator); D.Z. (it-TV wrapper)

Resources: A.R., S.L.R., M.B. and C.M.C.

Investigation — sample preparation: S.E.L.

Investigation — *in crystallo* spectroscopy: D.Z., S.E.L., M.C., S.M.K., S.L.R. and T.J.L.

Investigation — serial crystallographic data collection: S.E.L., R.Kl., M.B., C.M.C. and V.U.C.

Investigation — solution spectroscopy: G.L.G.M. and V.U.C.

Investigation — temperature-ramp spectroscopy: A.C.

Investigation — temperature calibration: M.K.

Investigation — multiscale simulations: P.N., R.Ku. and I.S.

Formal analysis: D.Z., V.U.C., T.J.L., S.B., A.C. and C.M.C.

Visualization: D.Z., G.L.G.M. and V.U.C.

Writing — original draft: D.Z., R.Ku., I.S., T.J.L. and V.U.C.

Writing — review and editing: all authors.

Supervision: V.U.C., T.J.L. and I.S.

Project administration: V.U.C.

Funding acquisition: V.U.C., T.J.L. and I.S.

## Competing interests

The authors declare that they have no competing interests.

## Data, code, and materials availability

Software for extrapolation-factor estimation is available as xtr-estimator (Sebastian Bielfeldt and Thomas Lane; https://github.com/cvazz/xtr-estimator). The it-TV processing wrapper is available at https://github.com/dmzabelskiy/tv_extrapolation_wrapper. Atomic coordinates and structure factors have been deposited in the Protein Data Bank under accession codes 32CE (OCP_ECH_, dark, 250 K), 32CG (OCP_ECH_^Y^, 405 nm, 250 K), 32BS (OCP_ECH_, dark, RT), 32BZ (OCP_ECH_^Y^, 520 nm, RT), and 32CK (OCP_CAN_, dark, RT).

All other data needed to evaluate the conclusions in the paper are present in the paper or the supplementary materials.

## Supplementary Materials

Materials and Methods

Supplementary Text

Figs. S1 to S17

Tables S1 to S4

References (37–85)

## Notes

### Competing Interest Statement

The authors have declared no competing interest.

