## Supplementary material for "Carotenoid ring rotation enables nonlinear feedback in cyanobacterial photoprotection": SM

Corresponding authors: thomas.lane@desy.de (T.J.L.); v.u.chukhutsina@vu.nl (V.U.C.)


**This file includes:**

Materials and Methods
Supplementary Text
Figs. S1 to S17
Tables S1 to S4
References (37–85)

### Materials and Methods

#### OCP expression, purification and crystallization

The gene encoding OCP from Synechocystis PCC 6803, slr1963, was inserted into the pET28a vector between the NdeI/XhoI sites, resulting in an OCP-pET28 plasmid encoding a G-S-S-[6X His Tag]–OCP at the N-terminus. To promote canthaxanthin (CAN) incorporation *in vivo*, the OCP-pET28 plasmid was co-expressed with the pAC-CANTHipi plasmid (gift from Francis X Cunningham Jr, Addgene plasmid # 53301). To promote echinenone (ECH) incorporation *in vivo*, the OCP-pET28 plasmid was co-expressed in *E. coli* BL21-Gold (DE3) with two other plasmids: the pAC-BETA plasmid containing four beta-carotene-producing genes CrtB, CrtE, CrtI and CrtY (Addgene plasmid #53272, a gift from Francis X. Cunningham Jr.) and the pBAD LIC vector containing the CrtO gene from Synechocystis PCC 6803.

To transform both systems, cells were heat-shocked at 42°C for 45 s without shaking, returned to ice for 2 min, and recovered in 250 µl of antibiotic-free LB medium for 60 min at 37°C with shaking. Aliquots of 50–100 µl were spread on pre-warmed LB agar plates containing the proper antibiotics.

*E. coli* cells containing two (CAN) plasmids were grown in LB medium containing kanamycin (25 µg/ml) and chloramphenicol (25 µg/ml) at 37°C until the absorbance at 600 nm reached 0.6–0.8. Then 0.2 mM IPTG was added to induce OCP expression, and the culture was grown for 16–18 h at 26°C before harvesting the next day.

*E. coli* cells containing three (ECH) plasmids were grown in LB medium containing kanamycin (25 µg/ml), ampicillin (50 µg/ml) and chloramphenicol (25 µg/ml) at 37°C until the absorbance at 600 nm reached 0.5–0.6. After induction with arabinose (0.02%), the culture was allowed to grow overnight at 37°C. The following day, the culture was diluted in fresh LB medium with 0.02% arabinose. When the culture reached OD600 ∼0.8–1 at 37°C, 0.2 mM IPTG was added to induce OCP expression. The culture grew at 26°C overnight before harvest the next day. Cells were harvested and pelleted by centrifugation for 15 min at 5000 × *g* at 4°C and were subsequently stored at −20°C.

Purification was carried out at 4°C as follows: cell pellets were thawed and resuspended in lysis buffer (40 mM Tris pH 8, 300 mM NaCl, and 10% glycerol) supplemented with DNase I (0.1 mg/ml) (Roche) and protease inhibitors (1 tablet per 100 ml) (Sigma) followed by cell disruption in a microfluidizer with 5 passes at 15,000 psi (LM10 Microfluidizer, Microfluidics, USA). Lysed cells then underwent ultracentrifugation at 35,000 × *g* for 60 min, after which the clarified fraction was collected and incubated overnight with pre-equilibrated HisTrap $Ni^{2+}$ resin (GE Healthcare) under gentle shaking. The following day, the resin was mounted in a column and washed with five column volumes (CV) of lysis buffer (wash 1) followed by three CV of lysis buffer supplemented with 20 mM imidazole (wash 2). The protein was then eluted with imidazole buffer (40 mM Tris pH 8, 300 mM NaCl, 10% glycerol, and 200 mM imidazole) and was dialyzed into a desalted buffer of 40 mM Tris pH 9, 0 mM NaCl and 10% glycerol. Holo-OCP was subsequently separated from apo-OCP using anion exchange chromatography with DEAE 650 M resin (Tosoh, Japan) in a gravity column by performing a stepwise NaCl gradient at 0, 10, 25, 40, 60 and 100 mM NaCl at pH 9. The purest fraction of holo-OCP, assessed by the absorbance of the carotenoid at 495 nm relative to 280 nm, eluted at 25 mM NaCl. Eluted fractions with a 280 nm to 495 nm ratio of 1:2.4 or higher were retained for crystallization.

To obtain cubic-shaped crystals of 10 µm in each dimension, batch crystallization was performed. Protein solution was exchanged into a buffer of 10 mM Tris pH 7.4 and concentrated to 13.5 mg/ml. This concentrated protein was then mixed in a 2:1 ratio with crystallization buffer (450 mM NaAc pH 4.5, 3% glycerol and 40.5% PEG 20,000) to form a slurry with final concentrations of 9 mg/ml holo-OCP, 150 mM NaAc pH 4.5, 1% glycerol, and 13.5% PEG 20,000. After incubation of the slurry for 5-6 days at 19°C, crystals reached their final size and morphology (Fig. 2D).

#### *In crystallo* optical spectroscopy

UV/Vis absorption spectra of OCP crystals were recorded on the TR-*ic*OS instrument (*25*) at the *ic*OS laboratory (*24*) of the European Synchrotron Radiation Facility (ESRF, Grenoble, France) at room temperature (20°C). Crystals were illuminated using high-power fiber-coupled LEDs (Thorlabs, Newton, NJ, USA), each coupled to the TR-icOS microscope through a 400 µm optical fiber. Six LED wavelengths were used: 405, 430, 455, 470, 505 and 530 nm (Thorlabs item numbers M405FP1, M430F1, M455F3, M470F4, M505F3 and M530F3). The drive current of every LED was individually set with a compact LED driver (LEDD1B, Thorlabs), whose output current could be tuned, so that the optical power delivered at the sample plane was normalized to the same value for all six wavelengths; the delivered power was verified with a calibrated power meter (model S130C with PM100D console, Thorlabs) and was 65 µW per wavelength (the nominal driver set point corresponded to 6.5 mW at the fiber launch). Because the six LEDs were matched in delivered radiant power rather than in photon flux, the incident photon flux differed between wavelengths in inverse proportion to the photon energy, from $1.3 \times 10^{14}$ photons $s^{-1}$ at 405 nm to $1.7 \times 10^{14}$ photons $s^{-1}$ at 530 nm. The illumination spot at the sample plane had an approximately Gaussian intensity profile with a diameter of 92 µm ($1/e^2$ diameter, measured using a beam profiler; see (*25*)), corresponding to a spatially averaged irradiance of ≈1.0 W $cm^{-2}$ (peak ≈2.0 W $cm^{-2}$).

Each single-wavelength measurement series followed a fixed protocol. First, a pre-illumination (0-min) sample absorption spectrum was recorded five times. The LED was then switched on for 5 min, switched off manually, and five more UV/Vis spectra were acquired. This data acquisition phase took approximately 1 min on average. The 5-min-illumination / 1-min-measurement cycle was repeated nine times.

In the two-color experiment (Fig. S6), the complete 45-min series was first recorded with the 505 nm LED, after which the LED was exchanged for the 405 nm LED and a second 45-min series was recorded. LED exchange took approximately 2 min, and the crystal position was not changed during the full 90-min series.

#### Processing of the TR-icOS spectra

Before any downstream processing or visualization, the following processing was performed on all TR-icOS data. First, the UV-Vis absorbance was calculated for each acquisition using $A(\lambda) = -\log_{10}\{[S(\lambda) - D(\lambda)]/[R(\lambda) - D(\lambda)]\}$, where S, R and D are the sample, reference (buffer) and detector-dark counts.

Spectra were zeroed by subtracting their median differences from the replicate mean over 300–800 nm. Remaining spectra were averaged to produce an estimate of the absorbance for that time and wavelength, and a linear baseline correction was applied by fitting a line to absorbance values between 650 and 800 nm. Finally, to account for total absorbance differences due to the fact that different crystals have different thicknesses and therefore pathlengths, a multiplicative scale factor for each crystal $s_c$ was estimated by the maximum of its pre-illumination spectrum over 450–550 nm.

Inverse variances were used as a weight during spectral fitting. To estimate the variance of each absorbance value, the following procedure was employed. Variances were averaged across timepoints within the same crystal/illumination wavelength set, weighted by their replicate degrees of freedom (weight: $n$-1, with $n$ the number of replicates), then smoothed by a nine-pixel running median. Adjacent detector pixels were then combined, producing 431 fit bins within 300–800 nm (approximately 1.2 nm spacing per bin). The variance of each binned mean was calculated from the pooled pixel variances and retained replicate count, assuming independent neighboring pixels. The mean spectra themselves were not smoothed.

For display, in Fig. 2 and Fig. S1, A and B, changes relative to the measured pre-illumination spectrum were shifted to zero mean over 700–800 nm, divided by $s_c$ and added to the corrected, normalized pre-illumination spectrum. The spectra in Fig. 2 and Fig. S1 were smoothed by a Savitzky–Golay filter for plotting purposes only. By contrast, Fig. S6 reports unsmoothed, two-pixel-binned spectra with the previously discussed 700–800 nm offset and dark normalization.

#### Spectral decomposition and exploratory kinetics of the TR-icOS data

Both $\mathrm{OCP_{ECH}}$ and $\mathrm{OCP_{CAN}}$ were independently spectrally decomposed using the same procedure. Specifically, we employed weighted multivariate curve resolution by alternating least squares (MCR-ALS; ref. (*26*)), a constrained version of non-negative matrix factorization (NMF). Population coefficients were fit independently at each measured time according to the following model:

$$\mathrm{A_c}(\lambda,\mathrm{t}) = \mathrm{s_c}[\mathrm{P_{O,c}(t)S_O}(\lambda) + \mathrm{P_{Y,c}(t)S_Y}(\lambda) + \mathrm{P_{cis,c}(t)S_{cis}}(\lambda)] + \mathrm{B_{bg,c}}(\lambda) + \mathrm{o_c(t)}.$$

where the basis component spectra $\mathrm{S_O}$, $\mathrm{S_Y}$ and $\mathrm{S_{cis}}$ were shared (but distinct for ECH and CAN). $\mathrm{S_O}$ was fixed to the mean of that protein's scaled, baseline-corrected pre-illumination spectra. $\mathrm{S_Y}$ and $\mathrm{S_{cis}}$ were fit with nonnegative values below 700 nm; to establish a consistent baseline, the arithmetic means of $\mathrm{S_Y} - \mathrm{S_O}$ and $\mathrm{S_{cis}} - \mathrm{S_O}$ over 700–800 nm were constrained to zero while their spectral shapes within this band remained free. To account for scattering, reference differences and crystal-specific deviations from the shared dark spectrum, the spectral model includes a fit, signed residual static spectrum $\mathrm{B_{bg,c}}(\lambda)$ for each crystal and a fit wavelength-independent offset $\mathrm{o_c(t)}$, with $\mathrm{o_c}(0) = 0$. Finally, the populations $\mathrm{P_{X,c}}$ were constrained to be nonnegative and have unity sum, with $\mathrm{OCP^O}$ fully populated at time zero.

A sequential, irreversible, first-order rate model was then fit:

$$\mathrm{dP_O/dt} = -\mathrm{k_{12}}\ \mathrm{P_O},$$

$$dP_Y/dt = k_{12}\, P_O - k_{23}\, P_Y, \text{ and}$$

$$dP_{cis}/dt = k_{23}\, P_Y,$$

starting from pure $OCP^O$ ($P_O = 1$). The two independent apparent rate constants $k_{12}$ and $k_{23}$ were fit for each LED wavelength by minimizing the sum of squared errors (SSE) to the MCR populations. The rate curves therefore describe, rather than determine, the MCR-ALS decomposition. Table S4 reports the single-color rates reported in Fig. 3 and Fig. S1. Reported parameter uncertainties are standard errors calculated from the Jacobian of the least-squares fit, with the covariance scaled by the residual variance. Rate constants were fit as $\log(k)$, and uncertainties in $k$ were calculated by error propagation: $SE(k) \approx k \times SE(\log k)$.

An independent MCR-ALS analysis was performed to interpret the wavelength-switching experiment reported in the main text (Fig. S6). The same spectral model and constraints were applied to this dataset alone, with $S_O$ fixed to its own corrected, normalized pre-illumination spectrum; no rate model was fit.

#### Optical spectroscopy at low temperatures

Absorption spectra of $OCP_{ECH}$ crystals were recorded at 250 K at the off-line spectroscopy facility of the MicroMAX beamline at the MAX IV Laboratory (*30*, *37*). Crystals were mounted on a MiTeGen MicroRT capillary and illuminated at 405 nm at an average irradiance of 0.46 W $cm^{-2}$ for up to 110 min.

Absorption spectra of $OCP_{ECH}$ in solution at 250 K and 252 K were acquired using an Oxford Cryosystems Cryostream 1000 with a 10 mm × 0.05 mm demountable liquid cell, positioned inside a custom-built cryostat holder for an Agilent 8453 UV-Vis spectrophotometer. The temperature was set to 248.5 K and measured to be 250 K. A blank was acquired by first filling the liquid cell with buffer and waiting 45 minutes for temperature equilibration. The liquid cell was then filled with $OCP^O$ solution mixed with 50% glycerol at an optical density of about 0.65 (50 µm pathlength). Control measurements confirmed that the probe light did not induce $OCP^O \rightarrow OCP^R$ conversion in the dark. UV-Vis spectra were recorded until an additional 2 h of illumination produced no further changes, up to a maximum of 49 h, the longest period over which the cryostat could maintain vacuum and low temperature. First, we acquired an $OCP^O$ spectrum prior to illumination and then began irradiating the sample from the side of the cryostat using a 405 nm laser diode, 800 mW in CW mode, with a spot size of 10 mm × 4 mm (irradiance of about 2 $W/cm^2$). We tracked the spectral evolution over 49 h, temporarily turning off illumination during spectral acquisition to avoid detector saturation at 405 nm. The measurement was repeated at a set temperature of 250 K (actual temperature 252 K), and the same spectral features could be reconstructed, though with a higher percentage of red-form conversion. Measurements at lower temperatures proved unfeasible, as the reduced photoconversion rate would have prolonged the measurement time excessively. This confirms an actual temperature of 250 K as appropriate for cryo-trapping the $OCP^Y$ intermediate, as previously shown by Chukhutsina et al. (*12*), with the $OCP^Y$ spectrum showing a blue-shifted feature fully consistent with crystallographic data.

Absorption spectra of $OCP_{ECH}$ in solution at 253 K (Fig. S7) were recorded at the off-line spectroscopy facility of the MicroMAX beamline as described before. For each measurement, approximately 20 µL of protein solution was pipetted into a quartz capillary (3 mm outer diameter, 25 mm length), which was upended and mounted on a MiTeGen (Ithaca, NY, USA) goniometer base. An initial spectrum of the unilluminated, $OCP_{ECH}{}^{O}$ sample was recorded, after which the sample was illuminated for a defined interval with 405, 450, or 505 nm light at an irradiance of 0.2 W $cm^{-2}$, and subsequently a spectrum was collected. This was repeated to build a time-resolved series until full conversion to the trapped state, with measurements at 4, 10, 25, 40, 55, 70 and 80 min for the 405 nm dataset, and 4, 10, 20, 35, 50, 60 and 70 min for the 450 nm and 505 nm datasets. All spectra were acquired with a fiber-coupled spectrometer (AvaSpec-ULS2048CL-EVO, Avantes). Low-temperature spectra (Fig. 4 and Fig. S7) were decomposed by two-component non-negative matrix factorization (NMF) into $OCP^{O}$ and photoproduct signatures ($OCP^{Y}$ and $OCP^{R}$) and their fractions (*26*).

#### Temperature-ramp absorption spectroscopy

Temperature-dependent absorption spectra were recorded on a Labbot instrument (Labbot Analytics AB, Sweden) at the Center for Free-Electron Laser Science (CFEL), DESY. The instrument combines UV-Vis absorbance detection with static light scattering from a red laser recorded at 90°, under integrated temperature control over 6–85°C with 0.5°C precision and magnetic stirring at adjustable speed, in a standard optical cuvette. $OCP_{ECH}$ and $OCP_{CAN}$ samples were diluted to 30 µM in TRIS buffer (40 mM Tris, 10% glycerol, pH 8), the same base buffer used for the other solution measurements reported here, and 200 µL was loaded into a quartz cuvette (with a 10 mm path length and 2 mm inner width) together with a magnetic stir bar. A spectrum of buffer alone was recorded under identical conditions and used as the background. The samples were handled under dim light to prevent photoconversion. Absorption spectra were acquired from 400 nm to 650 nm at temperature setpoints from 20 to 65°C in 1°C increments. Spectra were recorded every 10 s throughout the ramp (18 spectra, ~2.8 min, per setpoint). To exclude the post-step equilibration period, only the final 8 spectra at each setpoint (~80 s) were used. They were median-combined into one equilibrium spectrum per temperature. Sample temperature was derived by the instrument from the sample-holder temperature using stored calibration offsets, specified to lie within 0.5°C of the true sample temperature. Each spectrum was baseline-corrected by subtracting its mean absorbance over 640–650 nm, a region in which no sample absorbance is expected. The resulting temperature × wavelength matrix (400–650 nm) was first analyzed by singular value decomposition (SVD). SVD splits the data into independent components, each with a spectrum, a temperature profile and a weight (singular value). It requires no model and was used to estimate how many spectrally distinct species are present. Components were considered significant when their singular values stood clearly above the noise level and their spectra and temperature profiles were smooth rather than random.

The matrix was then fit globally to a sequential scheme of temperature-dependent equilibria, with the number of states set by the SVD result: three states for $OCP_{CAN}$ ($OCP^{O}$ → $OCP^{R}$ → freeCar) and four states for $OCP_{ECH}$ ($OCP^{O}$ → $OCP^{O'}$ → $OCP^{R}$ → freeCar). Each step between consecutive states was described by a two-state van't Hoff equilibrium with a midpoint temperature ($T_m$) and an apparent enthalpy (ΔH). State populations were calculated from these equilibria. For each set of $T_m$ and ΔH values, the species-associated spectra (SAS) were obtained by linear least squares, and $T_m$ and ΔH were optimized against the full dataset by nonlinear least squares. States were named by their order in the sequence, not by fitting to reference spectra. Errors were estimated by repeating the fit 46 times, each time leaving out one temperature, and taking the spread of the results as the standard error.

#### Nanodrop UV–Vis spectroscopy of OCP microcrystals

Microcrystals of $OCP_{ECH}$ were harvested from chips after X-ray data collection and resuspended in 4 µL of buffer (150 mM sodium acetate pH 4.5, 13.5% (w/v) PEG 20,000, 1% (v/v) glycerol). Aliquots of 0.5–1 µL were measured sequentially on an Implen NanoPhotometer N60 (Implen GmbH, Munich, Germany) at the Biological Laboratory of MAX IV, with buffer as the blank. Absorption spectra were recorded from 200 to 800 nm in virtual path-length mode, with 2–10 replicate acquisitions per drop and 7–30 independent drops per condition. All measurements were performed under dim light.

Spectra were processed as follows. Replicate acquisitions in which more than 5% of the data points were saturated were discarded, and the remaining replicates were averaged to give one spectrum per drop. A baseline was corrected by fitting and subtracting a first-degree polynomial over 650–800 nm, followed by re-zeroing to the mean absorbance at ≥750 nm. Wavelength-dependent scattering from microcrystals was corrected by fitting a Rayleigh function ($a \cdot \lambda^{-4} + b$) to the non-absorbing regions (305–375 and 640–900 nm) using linear least squares and subtracting the fit. Spectra were then normalized to their absorbance at 280 nm. Drops were excluded if the corrected, normalized absorbance fell below −0.25 at any wavelength, indicating over-subtraction of the scattering background, or if their point-to-point noise (standard deviation of successive differences) was an outlier relative to other drops under the same condition (robust *z*-score >3.0).

#### Serial X-ray data collection

A purpose-built fixed-target delivery platform for microcrystals was utilized (*38*). Crystals were first cryoprotected by gradually increasing glycerol content in the buffer up to 25%. A 1.5 µL sample of microcrystals was sandwiched on a chip between two 6 µm Mylar membranes, which were mounted on a holder featuring a circular window of 6.5 mm enabling the transmission of X-rays. The chip was then aligned perpendicular to the X-ray beam. The sample was first equilibrated in a cryostream (Oxford Cryosystems Cryostream 1000) set to 250 K; the chip temperature at this setpoint was verified independently by ruby fluorescence thermometry (see *Temperature calibration*). The chip was then rotated by 45° toward the laser and then rotated back for data collection. Illumination was performed using a 405 nm continuous-wave diode laser (L405A1, Thorlabs) with a spot diameter of 3.6 mm (FWHM) and an intensity of 0.45 $W/cm^2$ for 65 minutes. Crystals were viewed on MXCuBE3 (*39*) and appropriately sized grids were selected for data collection. The data were collected using the standard grid scan of the beamline, a two-dimensional raster of vertical lines. The beam is approximately elliptical: its horizontal width is set by the diameter of the circular beam-defining aperture (15 or 20 µm; see below), whereas its vertical width is 4–5 µm. Adjacent vertical lines were separated horizontally, center to center, by one aperture diameter, so that exposed regions did not overlap. Along each line the chip moved continuously, without shuttering, by one aperture diameter per detector frame. The laser was switched off for the duration of data collection. The data at cryogenic temperature were collected at MicroMAX (*30*) with a 15 µm aperture (X-ray beam size of approximately 5 µm (V) × 15 µm (H)), a wavelength of 0.9544 Å (photon energy of 12.99 keV; double-crystal monochromator,

DCM) and a flux of $\sim 5 \times 10^{12}$ photons $s^{-1}$ at 100% transmission, and recorded on an Eiger2 X CdTe 9M photon-counting detector with a sample-to-detector distance of 178 mm and a frame time of 10 ms (proposal 20240701, October 2024).

The data at room temperature were collected at MicroMAX (*30*) with the same detector. The 520 nm $OCP_{ECH}$ and the $OCP_{CAN}$ datasets (proposal 20251850, May 2026) were collected using the DCM at a photon energy of 12.66 keV (wavelength of 0.9793 Å), a flux of $\sim 5 \times 10^{12}$ photons $s^{-1}$ at 100% transmission, a 20 µm aperture (X-ray beam size of approximately 5 µm (V) × 20 µm (H)), a frame time of 5 ms and a sample-to-detector distance of 165.7 mm. The 405 nm room-temperature series (proposal 20251850, June 2026) was collected using a multilayer monochromator (MLM) at a photon energy of 13.7 keV (wavelength of 0.9050 Å), for which the flux at 100% transmission is $1 \times 10^{14}$ photons $s^{-1}$, with a frame time of 5 ms and the resolution at the detector corner set to 1.22 Å. For the room-temperature datasets, the $OCP^{Y}$ data were obtained by illuminating crystals with a 520 nm continuous-wave laser, defocused to a 6 × 6 mm spot covering the chip window, at a power of 36 mW (0.1 $W/cm^2$) for 2 h. For the $OCP^{cis}$ series, crystals were illuminated with a 405 nm continuous-wave laser at a power of ~17 mW (0.1 $W/cm^2$) for either 30 min or 1 h.

#### Temperature calibration

The temperature of microcrystals held on a serial-X chip in a cold gas stream is not in general equal to the cryostream setpoint, and the cryotrapping experiments reported here depend on holding the sample within a narrow temperature window. The chip temperature was therefore calibrated independently rather than inferred from the setpoint. Calibration was performed at the MicroMAX beamline by ruby fluorescence thermometry (*40*): a chip of the type used for data collection was loaded with ruby microcrystals (20–50 µm) in place of protein sample, mounted on the goniometer and cooled with the same Oxford Cryosystems cryostream nozzle. Ruby fluorescence was excited at 532 nm using the steady-state diode-laser illumination platform installed at MicroMAX, and the chip temperature was recovered from the temperature-dependent wavelength shift of the two ruby R-line emission peaks.

Chip temperature was measured against cryostream setpoint from 200 to 290 K in two geometries: with the chip surface perpendicular to the cryostream (90°) and with the chip rotated by 45° toward the laser, the geometry used for illumination here. At setpoints of 250 K (−23.15°C) and above, the two geometries give chip temperatures that agree within experimental error and track the setpoint closely, so that in this range the calibration is independent of chip orientation. Below 250 K the two curves diverge and the chip runs progressively warmer than the setpoint, markedly more so in the 90° than in the 45° geometry (at a 200 K setpoint, 207 ± 4 K at 45° versus 222 ± 4 K at 90°). The fixed-target measurements reported here were made at a 250 K setpoint, which lies within the orientation-independent regime. The full calibration curve is shown in Fig. S16. Temperatures quoted for the fixed-target experiments are calibrated chip temperatures unless explicitly identified as setpoints. For the temperature-ramp experiments, sample temperature was instead derived by the instrument from the sample-holder temperature using stored calibration offsets specified to lie within 0.5°C of the true sample temperature (see Temperature-ramp absorption spectroscopy). The temperature of the solution samples during low-temperature optical spectroscopy, performed using an Oxford Cryosystems cryostream 1000, was determined with a thermocouple. A systematic offset of 1.5-2 K was observed (see section ‘Optical spectroscopy at low temperatures’).

#### Serial crystal data processing

Data were processed with CrystFEL version 0.12.0 (*41*) using a CrystFEL-based (*41*, *42*) data reduction workflow implemented by MAX IV, which automatically determines the beam position for each shot, then selects peakfinder8 (*43*) parameters by optimizing indexing rates (GoPRESTO module version 0.14.0). Subsequently, diffraction images are indexed with indexamajig, using the peakfinder8 algorithm for Bragg-peak detection and xgandalf (*44*) for indexing. During data collection, we used the following peak-finding parameters: a minimum signal-to-noise ratio of 5, a minimum of 2 pixels per peak and a minimum of 10 peaks per frame, with integration radii of 2, 4 and 6 pixels describing the radii, in pixels, of the integrated peak area, a discarded annulus, and the background region.

After indexing, all frames belonging to the same crystal batch, comprising both dark and laser-illuminated data, were combined into a single stream file. This combined stream was corrected for indexing ambiguities using CrystFEL’s ambigator (actual symmetry −3m1_H, apparent symmetry 6/mmm, 1000 iterations). The data were then scaled and merged with partialator (partiality model unity, symmetry −3m1_H, 10 iterations, maximum ADU 7000). Processing the dark and laser-illuminated frames together ensured that both were placed on a common scale. The two states were separated only at the final merging step, using the custom-split option of partialator. The datasets were then reindexed with POINTLESS (*45*) using the dark reference model to ensure a consistent indexing convention.

In the room-temperature 405 nm ($OCP^{cis}$) dataset, the $a$ and $b$ axes of the illuminated crystals were sharply unimodal (83.50 ± 0.06 Å), while the $c$ axis was bimodal (90.06 ± 0.33 Å). By contrast, the corresponding dark data showed a narrow unimodal distribution ($c$ = 90.32 ± 0.07 Å). To separate the observed populations, the illuminated lattices were therefore split at $c$ = 89.9 Å into a short-$c$ subset (60,935 indexed crystals) and a long-$c$ subset (102,945 indexed crystals). Each subset was scaled with the dark data (custom-split) and processed as described above.

Each dataset was truncated at the shell where $CC_{1/2}$ values from merging (partialator) dropped below 50% (*46*), which dictated the final reported resolutions. Table S1 gives the data-collection statistics for the measured datasets.

#### Determination of the ground-state structures

For the dark data, the structure of the orange carotenoid protein bound to canthaxanthin (PDB ID 7ZSF) was used as the molecular-replacement search model. Initial maps were generated with DIMPLE version 2.6.2 (*47*) using default parameters. In every case, the structure was solved in space group $P3_221$ with one molecule in the asymmetric unit (ASU), in agreement with previously reported structures (*10*). The models were refined with phenix.refine from the Phenix suite (version 2.0-5936) (*48*) and completed through iterative cycles of manual rebuilding in Coot (version 0.9.8) (*49*) alternated with phenix.refine. The quality of the final models was assessed with MolProbity (*50*) as implemented in Phenix. Refinement statistics are given in Table S1.

#### Difference map calculation and structure factor extrapolation

For each of the two $OCP_{ECH}$ dark/illuminated datasets we built models for, extrapolated structure factor amplitudes were determined using a three-step process: computing a denoised set difference amplitudes, estimating an extrapolation factor, and adding the amplified difference coefficients to the dark-state coefficients.

For the first step, we computed difference amplitudes and then denoised them using k-weighting and iterative total-variation (it-TV) phase retrieval (*51*), as implemented in *meteor*. We retained the common Miller indices and scaled the two sets of observed amplitudes independently to the amplitudes calculated from the refined dark model, using uncertainty-weighted anisotropic scaling with a Huber loss (*51*). The initial illuminated-state phases were set to $\varphi_{dark}$ and subsequently updated by it-TV phase retrieval, while the dark map remained fixed (*51*). In each cycle: (1) the difference density was denoised in real space by total-variation minimization (*52*); (2) the result was transformed back to Fourier space (structure factors) and added to the dark structure factors; and (3) the amplitudes of the sum were projected onto the measured |F_light|, so that only the unobserved light-state phases are modified. During this process, the TV regularization weight was selected by maximizing the negentropy of the denoised map. Iteration was limited to 20 cycles and stopped following phase convergence or a decrease in map negentropy. The final difference coefficients were *k*-weighted (*53, 54*), with *k* chosen by maximizing negentropy.

To estimate an extrapolation factor $\chi$, we used the vacuum level matching method of Bielfeldt, Chapman and Lane as implemented in xtr-estimator (*55*). Note that the extrapolation factor is related to but distinct from the physical occupancy of the light state in the crystals, which we denote $\alpha$. Vacuum level matching assumes that some dark-state density is completely displaced from a discrete region on illumination, and therefore the extrapolation factor can be estimated by increasing the estimate until the extrapolated map reaches the vacuum level (physical minimum density) in a significantly sized region. Mathematically, for a voxel vacated in the light state, the extrapolated density satisfies $\rho_0 + \Delta\rho/\chi = 0$. The corresponding per-voxel estimate of the extrapolation factor is $\tilde{\chi} = -\Delta\rho/\rho_0$, where $\rho_0$ is the dark-state density on the same map scale (Fig. S8, A and B) (*55*). To estimate the extrapolation factor for the entire map, we ranked retained voxels from the most to the least negative difference density and calculated the cumulative mean and standard deviation of their ratios. We heuristically identified a trustworthy region of strong signal, taking the most negative features where the mean of $\tilde{\chi}$ plus three standard deviations does not exceed the $\tilde{\chi}$ expected for the solvent density (0.4 $e^-$ $Å^{-3}$). We estimated $\chi$ from the cumulative mean at the first voxel past the midpoint of this interval on the difference-density axis.

The final dark models gave $\chi = 0.084$ (405 nm) and 0.105 (520 nm), with multipliers $1/\chi = 11.86$ and 9.56. For refinement, we added the complex it-TV difference coefficients, scaled by $1/\chi$, to the dark-state coefficients. We estimated the light-state fractions $\alpha$ (occupancies) separately from the measured illuminated amplitudes (Fig. S8, C and D).

For comparison (Fig. S9), conventional isomorphous difference maps were computed with phenix.fobs_minus_fobs_map. The it-TV maps show difference features comparable to those in the conventional maps but with higher signal-to-noise (Fig. S9). The difference maps of the c-axis subsets (Fig. S11) were computed with meteor.phaseboost as described above (*51*),

#### Manual building of the light-activated model

The refined ground-state (dark) model was used as the starting point for the light-activated structure and was rebuilt manually against the extrapolated light-state map in Coot (version 0.9.8) (*49*). Regions showing clear conformational rearrangement in the extrapolated density, in particular the carotenoid chromophore and the protein residues lining its binding pocket, were rebuilt and adjusted through iterative cycles of manual fitting and real-space refinement until the model matched the extrapolated density, yielding a model of the light-activated state. Polder maps were calculated with phenix.polder (*56*) support the overall placement of the carotenoid in both extrapolated structures (Fig. S10).

#### Estimation of the light-state occupancy

We estimated the light-state fraction $\alpha$ in each illuminated dataset by combining its complete dark-state and extrapolated light-state models. We scanned $\alpha$ from 0 to 1 in steps of 0.01, multiplying each dark-state atom’s original occupancy by $1 - \alpha$ and each light-state atom’s original occupancy by $\alpha$. At each trial light-state fraction $\alpha$, we held the atomic coordinates and displacement parameters of the composite model fixed, fit bulk-solvent and anisotropic scale parameters against the measured illuminated amplitudes using phenix with a common solvent mask, and recorded $R_{free}$. We fit an unweighted quadratic to the $R_{free}$ values, producing an estimate of $\alpha = 0.182$ for the echinenone-bound OCP dataset cryo-trapped under 405 nm illumination and $\alpha = 0.217$ for the room-temperature echinenone-bound OCP dataset photoselected at 520 nm for 2 h (Fig. S8, C and D). Table S1 reports the model statistics calculated at the determined occupancies.

#### Molecular simulations

The crystal structure of the $OCP_{ECH}$ in the dark-adapted ($OCP^O$) and photoconverted (extrapolated $OCP^Y$ 405 nm/250 K structure) states were used as the starting point for the simulations and prepared as detailed below. Standard amino-acid residues were described using the AMBER ff14SB force field (*57*), water molecules were represented using the TIP3P model (*58*), and chloride ions were described using the general AMBER force field (GAFF) (*59*). For ECH, missing hydrogen atoms were added in ChimeraX 1.9 (*60*) and the force field parameters were generated using the ‘antechamber’ program in AmberTools23 (*61*). The final AMBER topology and coordinate files were built using the ‘tleap’ program in AmberTools23.

The amino acid side chains, backbone hydrogen atoms, water molecules, and the ECH hydrogen atoms were subsequently minimized using the AMBER 20 package (*62*). During this molecular-mechanics (MM) minimization, harmonic positional restraints (force constant of 500 kcal $mol^{-1}$ $Å^{-2}$) were applied to the protein backbone heavy atoms, chloride ion, and the heavy atoms of ECH. Energy minimization was performed with 5000 steepest-descent steps for $OCP^O$ and 10000 steps for $OCP^Y$, followed by conjugate-gradient minimization until the root-mean-square (RMS) gradient was below 0.001 kcal $mol^{-1}$ $Å^{-1}$. The resulting structures were subsequently optimized using the hybrid quantum mechanics/molecular mechanics (QM/MM) approach. The QM region comprised ECH, $Cl^-$, Y201, W288, and R155, while the remaining protein and water molecules were treated at the MM level. The QM region was described using density functional theory (DFT) at the B3LYP-D3BJ/cc-pVDZ (*63–65*) level of theory, whereas the MM region was modeled using the AMBER ff14SB force field. During the optimization, the QM region and the surrounding protein side chains and water molecules within 5 Å of the QM region were allowed to relax, while the protein backbone and the remaining side chains and water molecules were held fixed and remained in their experimentally determined positions. Electrostatic embedding was employed in all our QM/MM calculations presented in this work to describe the interaction between the QM and MM regions (*66*). The QM/MM geometry optimizations were performed using the limited-memory Broyden–Fletcher–Goldfarb–Shanno (L-BFGS) algorithm as implemented in ChemShell (*67*), with single-point energies and gradients at each optimization step calculated using ORCA 6 (*68*). In the MM component of the ChemShell calculations, the 1–4 electrostatic and Lennard–Jones interactions were scaled by factors of 1/1.2 and 1/2, respectively (*69*).

From the optimized $OCP_{ECH}$ structures, the chloride ion and its nearby interacting partners, including ECH, Arg155, Thr275, and water molecules (Fig. S14E), were systematically modified to quantify the local interactions of $Cl^-$ within the binding pocket (Table S2, Table S3). Interaction energies of $Cl^-$ with its surrounding partners were calculated using the second-generation Absolutely Localized Molecular Orbital Energy Decomposition Analysis (ALMO-EDA2) (*70*) at the B3LYP-D3(BJ)/cc-pVTZ level of theory. ALMO-EDA2 is a modern first-principles electronic-structure-based energy-decomposition scheme that partitions the total intermolecular interaction energy into physically meaningful contributions, including permanent electrostatics, Pauli repulsion, induced polarization, charge transfer, and dispersion. The method is formulated to avoid basis-set superposition error (BSSE), thereby enabling a reliable decomposition and interpretation of intermolecular interaction energies. These calculations were used to assess both the strength and physical origin of $Cl^-$ stabilization within the optimized $OCP_{ECH}$ structures. All ALMO-EDA2 calculations were performed in the Q-Chem 6.4 program (*71*).

Vertical excitation energies and oscillator strengths were calculated for the QM/MM optimized structures. For each structure, the five lowest energy singlet excited states were computed using time-dependent density functional theory (TD-DFT). The calculations were performed on the QM region in the presence of the MM electrostatic environment. The excitation energies were benchmarked using the PBE, M06-L, TPSS, B3LYP, BHandHLYP, PBE0, M06, M06-2X, r2SCAN0, CAM-B3LYP, LC-BLYP, and wB97X functionals, with and without the Tamm–Dancoff approximation (TDA), in combination with the cc-pVDZ and cc-pVTZ basis sets. To assess the influence of different structural components of OCP on the excitation energies (spectral tuning), several QM-region definitions were considered. TD-DFT calculations were performed in ORCA 6 (*68*), interfaced with the ChemShell software package (*67*).

To further assess the electronic nature of the bright transition and the possible multiconfigurational character of electronic excitations, mixed-reference spin-flip TD-DFT (MRSF-TDDFT) (*72*) calculations were performed at the BHandHLYP/cc-pVDZ level of theory. The MRSF-TDDFT calculations were carried out using the GAMESS-US package (*73*) interfaced with TINKER (*74*).

The line shapes of absorption spectra were simulated to further characterize the overall UV-Vis absorption properties of ECH. Since vibronic simulations require consistent descriptions of the ground- and excited-state potential energy surfaces, ground-state QM/MM geometry optimizations were performed starting from the MM-minimized geometries in ORCA 6 at the ωB97X/cc-pVDZ level of theory with electrostatic embedding and the limited-memory quasi-Newton (L-Opt) optimizer (*68, 75*). The QM region comprised ECH, $Cl^-$, Y201, W288, and R155, and the flexible region included the QM region as well as the protein side chains and water molecules within 5 Å of it. Partial numerical harmonic frequency calculations were subsequently performed for ECH in the ground state using the same QM/MM partitioning and electronic structure method. Only ECH atoms were displaced, whereas energies and gradients were evaluated for the complete QM/MM system described above. The energy and gradient for the first bright excited state ($S_1$) were subsequently evaluated at the ground-state equilibrium geometry using the same level of theory. When calculating these ground- and excited state properties, the Lennard–Jones interactions were smoothly switched to zero between 10 and 12 Å (*76*), whereas the Coulomb interactions were clipped to zero at a cutoff distance of 12 Å (*76*). We used AMBER ff14SB force-field parameters (*57*) and scaled the MM 1–4 electrostatic interactions by factor of 1/1.2, whereas scaling factor of 1/2 for Lennard–Jones interactions was supplied by the parameter file (*69*). The active MM water molecules were treated as rigid TIP3P molecules by constraining both O–H bond lengths and the H–O–H angle (*58, 68*). All DFT and TD-DFT calculations were accelerated using the RIJCOSX algorithm (*77*), with auxiliary basis sets generated using ORCA’s AutoAux option (*68*).

The optimized ground-state geometry, vibrational frequencies, normal modes, and excited-state properties were used as input for FCclasses 3.0.4 (*78*). Franck–Condon factors were calculated using the vertical-gradient (VG) model, in which the excited-state potential-energy surface is approximated from its energy and gradient evaluated at the ground-state equilibrium geometry. The transition dipole moment was treated within the Franck–Condon approximation and normal modes were expressed in internal coordinates. To avoid artifacts arising from imaginary and low-frequency modes (expected to be damped by the environment) in the numerical frequency calculations, modes with frequencies below 100 $cm^{-1}$ were excluded from the vibronic-spectrum calculations. Vibronic absorption spectra were simulated at 300 K using the time-independent (TI) approach, in which contributions from individual vibronic transitions are summed according to their Franck–Condon factors and the Boltzmann populations of the initial vibrational states. Individual transitions were convoluted with Gaussian line shapes, with the half-widths at half-maximum (HWHM) of 0.03 eV, a width chosen to match the experimental lineshapes and thereby facilitate comparison. To account for potential overestimation of harmonic vibrational frequencies, we employed a scaling correction commonly used by the ωB97X-D/cc-pVDZ method (*79, 80*). Specifically, the vibronic energy separations were scaled by a factor of 0.953, while retaining the calculated 0-0 transition energies: $E_{scaled} = E_{0–0} + 0.953(E_{calc} – E_{0–0})$. This scaling decreases the vibronic band separation by up to 0.03 eV (1-4 nm) in our calculated spectra for $OCP^O$ and $OCP^Y$.

#### Supplementary Text

##### TD-DFT benchmarking

To investigate the origin of the spectral shift, vertical excitation energies and oscillator strengths were calculated for the QM/MM-optimized structures corresponding to the $OCP^O$ and $OCP^Y$ states. First, several TD-DFT functionals were benchmarked against the experimental data (Fig. S12A). Among the functionals tested, range-separated hybrid functionals were expected to capture the relevant excited-state physics most reliably. Accordingly, the benchmark calculations show that TDA-TD-DFT with the ωB97X/cc-pVDZ functional and basis set provides the closest agreement with experiment, yielding an excitation energy of 2.42 eV corresponding to the wavelength of 513 nm for $OCP^O$. Increasing the basis set to cc-pVTZ leads to a decrease of 0.03 eV in the excitation energy (excitation energy is 2.39 eV, which corresponds to 519 nm), whereas using TD-DFT without the Tamm–Dancoff approximation results in a decrease of 0.14 eV (excitation energy is 2.28 eV, which corresponds to 543 nm). Nevertheless, the spectral shift between $OCP^O$ and $OCP^Y$ was not affected noticeably due to error compensation. Therefore, the TDA-ωB97X/cc-pVDZ method was employed for the calculations discussed, as it captures the relevant excited-state physics of the bright absorption band while providing good agreement with the experimental values.

#### TD-DFT bright-state assignment

TD-DFT calculations show that, for all the models considered here, the lowest-energy bright transition corresponds to the $S_0 \rightarrow S_1$ excitation having the highest oscillator strength among the first five calculated excited singlet states. It should be noted that the electronic-state notation commonly used for carotenoids is often adopted in analogy to linear polyenes, for which the ground state and the lowest-energy optically allowed singlet excited state are described to have $1^1A_g^-$ and $1^1B_u^+$ symmetry, respectively (*81*, *82*). The bright carotenoid absorption band is commonly assigned to the $S_0 \rightarrow S_2$ transition, whereas the $S_1$ state is generally a dark $2^1Ag^-$-like state with double-excitation character (*35*, *82*), which is not reliably described by standard linear-response TDDFT (*83–85*).

In the protein environment, the symmetry is broken by structural distortions and electrostatic interactions with the surrounding matrix; consequently, the polyene-like symmetry labels do not apply, but remain useful approximate descriptors of the dominant electronic character of the states. The $S_1$ state obtained in the present TDDFT calculations should be interpreted as the optically allowed $1^1B_u^+$-like state rather than the dark $2^1Ag^-$-like state. The corresponding bright $S_0 \rightarrow S_1$ transition is dominated by the HOMO → LUMO excitation. Accordingly, despite the symmetry breaking induced by the protein environment, the symmetry character of the HOMO and LUMO (Fig. S17A) directly supports an approximate assignment of the $S_0 \rightarrow S_1$ transition as an $1^1A_g^- \rightarrow 1^1B_u^+$-like transition. This assignment is further supported by multi-configurational calculations using mixed-reference spin-flip TD-DFT (MRSF-TDDFT), which likewise identify the $S_0 \rightarrow S_1$ transition as the brightest transition. In contrast, the $S_0 \rightarrow S_2$ transition exhibits partial double-excitation character of approximately 18% for both $OCP^O$ and $OCP^Y$. In light of these results, the calculated vertical excitation energies (and wavelengths) of the $S_0 \rightarrow S_1$ transition and the spectral shifts between $OCP^O$ and $OCP^Y$ for different models are summarized in Table S2.

#### QM/MM refined versus experimentally determined structure

Comparison of the QM/MM-optimized $OCP^O$ and $OCP^Y$ structures shows that the main structural changes in ECH occur near the β1-ring and involve three *trans*-to-*cis* isomerizations: 6-s-*trans* to 6-s-*cis*, 7-*trans* to 7-*cis*, and 8-s-*trans* to 8-s-*cis*, corresponding to dihedral changes of approximately 172°, 178°, and 165°, respectively. A change close to 180° indicates a complete flip of the bond. In the crystallographic models, the corresponding change about the C6–C7 bond is smaller (148° at 405 nm and 154° at 520 nm; Materials and Methods). This difference of about 20° arises because the β1-ring region relaxes during geometry optimization (Fig. S14D). It should not be overinterpreted: the electron density next to the β1 ring is weak, so this is the least well-determined part of the experimental model.

Furthermore, a chloride ion is located approximately 3.7 Å from the closest heavy atom of the conjugated backbone of ECH, and its position differs by 0.49 Å between the experimentally determined $OCP^O$ and $OCP^Y$ structures (Fig. S14A). After geometry optimizations, the optimized structures were aligned with the corresponding experimental structures and visually inspected in ChimeraX 1.9. For $OCP^O$, the optimized ECH conformation remained largely unchanged relative to the experimental structure, with one notable movement of the $Cl^-$ ion by 0.53 Å (Fig. S14C). By contrast, energy minimization of $OCP^Y$ resulted in a remodeling of the carotenoid’s β1-ring region, with the largest displacement observed for the carbonyl oxygen atom (~1.3 Å). In addition, similar to the $OCP^O$ structure, the $Cl^-$ ion moved by 0.54 Å (Fig. S14D). Interestingly, geometry optimization brings the $Cl^-$ positions in $OCP^O$ and $OCP^Y$ slightly closer, with their separation decreasing from 0.49 Å in the experimental structures to 0.36 Å in the optimized structures (Fig. S14B). Since the protein backbone was kept frozen during geometry relaxation, the observed structural changes mainly arise from the side chains and water molecules. The root-mean-square deviations (RMSDs) of side chain heavy atoms between the experimental and optimized geometries show that most residue side chains and water molecules underwent only minor movements (RMSD < 0.5 Å), while only a few exhibited larger movements of more than 2 Å after optimization (Fig. S12, B and C). Within the first 8 Å coordination shell around ECH, all residue side chain RMSD values remain below or approximately equal to 1 Å, whereas residues with larger displacements are found only outside this region. In contrast, water molecules are more mobile, with three waters in $OCP^O$ and two waters in $OCP^Y$ displaced by more than 1 Å within the same 8 Å region. Following the structural assessment described above, the QM/MM-refined structures were used as the reference structures for subsequent interaction energy and spectroscopic analyses.

#### Spectral tuning mechanism

To understand the origin of spectral shifts induced by interactions of the carotenoid with the environment, electron density differences between the excited $S_1$ and the ground $S_0$ states were calculated (Fig. S17B). The difference density maps show an electron density movement from the region near the β2-ring of ECH toward the region near the β1-ring upon vertical excitation in both $OCP^O$ and $OCP^Y$. These electrostatic rearrangements explain the corresponding spectral tuning for different structural models (Table S2). The negative $Cl^-$ ion, which is close to the β1 ring, interacts repulsively with the electronic charge distribution of ECH and destabilizes the ground state ($S_0$) to a lesser extent than the excited state ($S_1$), resulting in a blue shift in the absorption spectra of both $OCP^O$ and $OCP^Y$. Moreover, because $Cl^-$ is located closer to the ECH conjugated backbone in $OCP^Y$, the magnitude of the change in the excitation energy is larger for $OCP^Y$ (0.25 eV) relative to $OCP^O$ (0.20 eV). This interpretation is further supported by excitation energy calculations in which $Cl^-$ is treated as an MM point charge (Table S2).

Furthermore, the density difference maps also reveal significant electron density accumulation at the β1 carbonyl oxygen atom upon $S_0 \rightarrow S_1$ excitation (Fig. S17B). Therefore, residues forming hydrogen bonds with the carbonyl oxygen stabilize negative charge accumulated on the oxygen in the excited state, thereby stabilizing the excited state itself. Such stabilization shifts the absorption of ECH to the red when residues hydrogen bond to the β1 carbonyl.

#### Chloride interaction energy calculations

To assess the binding mode of the unusual chloride ion bound in the OCP active site, interaction energies of $Cl^-$ with ECH and nearby binding-pocket partners were calculated as described above and summarized in Table S3. First, $Cl^-$ binding-pocket partners were selected based on their proximity to $Cl^-$ and their ability to stabilize the anion through electropositive groups, including hydrogen-bond donors from nearby residues and water molecules (Fig. S14E). Pairwise interaction energy analysis shows that $Cl^-$ is primarily stabilized through the attractive electrostatic interactions arising from permanent charge distributions of the surrounding binding-pocket partners. Among the partners, Arg155 provides the largest stabilizing contribution, with interaction energies of –71 and –72 kcal/mol in $OCP^O$ and $OCP^Y$, respectively, highlighting its particularly strong role in chloride retention. ECH also contributes significantly, with interaction energies of –18 kcal/mol in both $OCP^O$ and $OCP^Y$, indicating a direct stabilizing interaction between the chromophore and chloride. The remaining binding-pocket partners, including Thr275 and nearby water molecules, show weaker but non-negligible contributions, with interaction energies ranging from –17 to –12 kcal/mol, broadly comparable to the strength of typical H-bond interactions. These results identify Arg155 and ECH as the main contributors to chloride stabilization within the $OCP_{ECH}$ binding pocket.

The overall interaction energy of $Cl^-$ within the selected binding pocket was calculated by treating the binding-pocket partners as one fragment and $Cl^-$ as the second fragment. This calculation gives total $Cl^-$ interaction energies of –132 and –124 kcal/mol for $OCP^O$ and $OCP^Y$, respectively. It should be noted that these interaction energies represent fixed-geometry electronic stabilization within a selected local cluster, not a free energy or affinity.

##### Vibronic progression

Vibrationally resolved electronic absorption spectra simulated using the vertical gradient (VG) approximation for the ground-state QM/MM optimized geometry reproduce the principal vibronic features observed experimentally, although minor differences remain in the relative intensities and widths of individual bands (Fig. 4 and Fig. S13). The vibronic progression in the absorption spectra is more pronounced for $OCP^Y$ than for $OCP^O$. In both geometries, the lowest-energy absorption band is dominated by the 0–0 transition, with additional contributions from vibrational modes with frequencies below 250 $cm^{-1}$ (Fig. S13). The 0–0 transition-energy gap of 0.23 eV (E(0-0) = 2.54 eV/488 nm for $OCP^O$ vs. 2.77 eV/448 nm for $OCP^Y$) corresponds to a 40 nm blue shift, consistent with the vertical excitation-energy gap of 0.29 eV (54 nm blue shift). The higher-energy absorption bands arise predominantly from the 0–1 and 0–2 vibronic transitions of C=C stretching modes of the conjugated ECH backbone (1624 $cm^{-1}$ in $OCP^O$; 1618 and 1630 $cm^{-1}$ in $OCP^Y$; the modes are scaled by a factor of 0.953 as compared to the labeling in Fig. S13B), and their combination bands with the other modes (Fig. S13). The C=C stretching modes modulate bond-length alternation and couple strongly to the electronic excitation, whereas the $\beta_1$ ring contributes only minor displacements; thus, the vibronic progression is governed primarily by backbone vibrations, while residues hydrogen-bonded to the carbonyl group affect the excitation energy electronically. Furthermore, the more discretely distributed combination bands in $OCP^Y$ compared with their broader distribution in $OCP^O$, i.e., there are more intense combination bands in $OCP^O$ relative to $OCP^Y$, result in sharper vibronic features for $OCP^Y$.

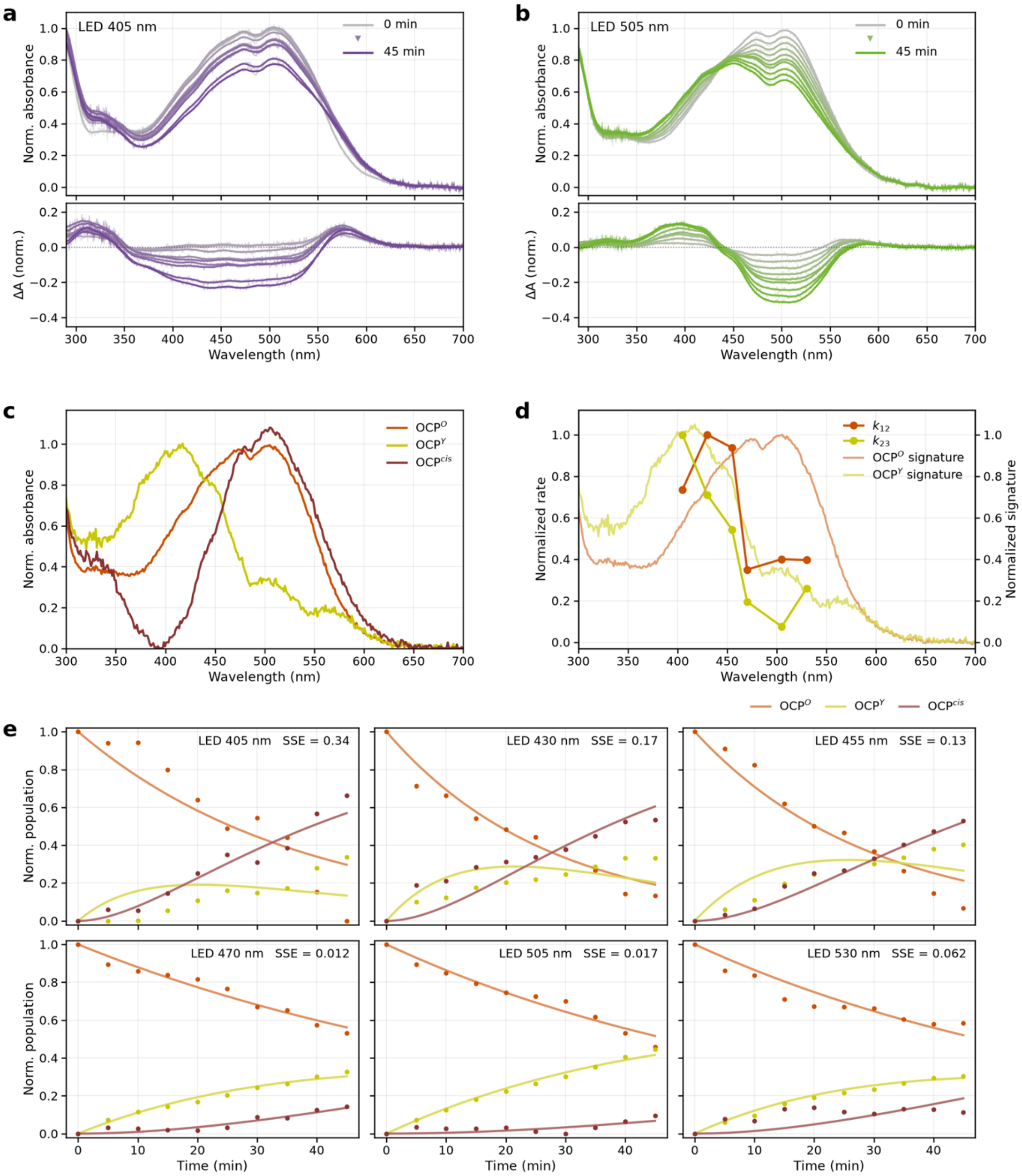


**Fig. S1. *In crystallo* kinetics of OCP crystals functionalized with canthaxanthin.** (**A**) Absorbance (top) and difference spectra relative to the pre-illumination spectrum (bottom) during 405 nm illumination (0–45 min). Faint lines, unsmoothed; solid lines, Savitzky–Golay smoothed. (**B**) As in (**A**), for 505 nm illumination. (**C**) Shared absolute component spectra from MCR-ALS of all six CAN series. (**D**) Normalized effective $k_{12}$ and $k_{23}$ values (points), overlaid on normalized O and Y spectra (lines, right axis). Rates and spectral samples are normalized separately to their maxima over the six LEDs. (**E**) MCR populations (points) and subsequent O → Y → cis fits (lines;). SSE, unweighted sum of squared population errors, reporting how well the rate model fits the MCR-ALS populations.

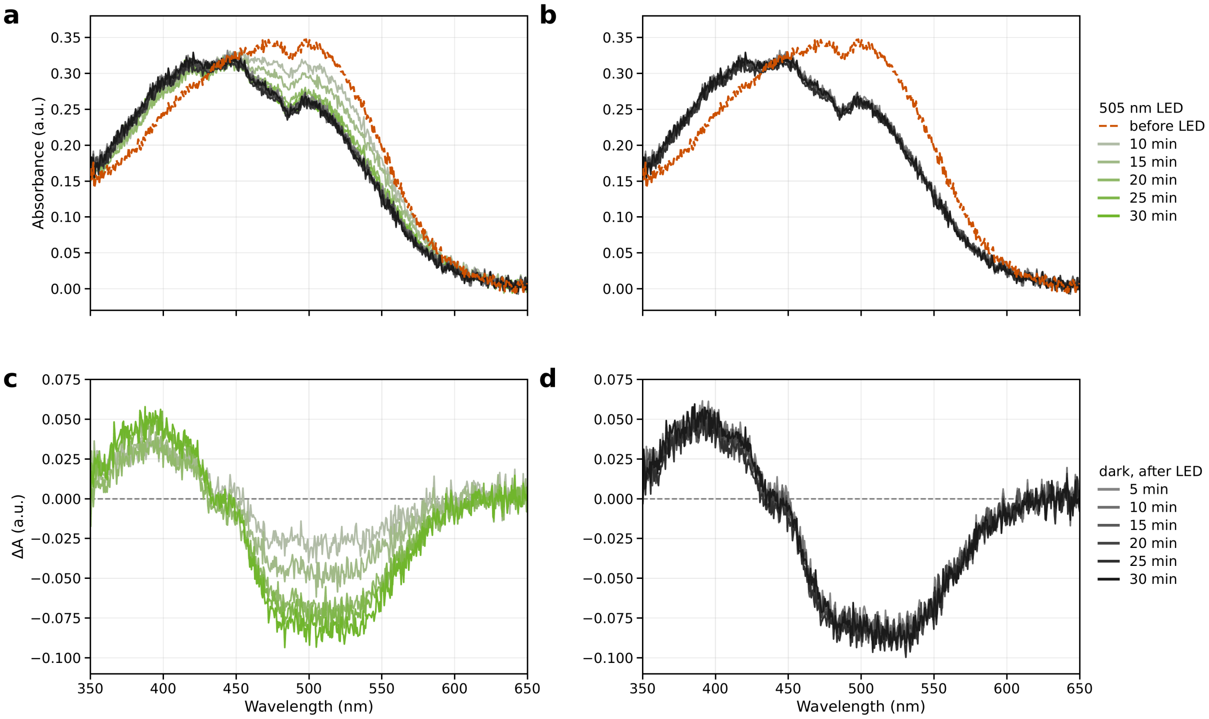


**Fig. S2. Illuminated $OCP_{ECH}$ microcrystals are stable the dark afterward.** (**A**) Spectra before illumination (dashed orange), after 10–30 min of 505 nm LED illumination (green, light to dark with time), and 5–30 min after the LED was switched off (gray to black). (**B**) The subset of spectra from (**A**) after the LED was switched off, shown together with the spectrum before illumination. (**C** and **D**) Difference spectra during illumination (**C**) and in the dark afterward (**D**). After illumination, the spectra of the crystal remained unchanged for 30 min in the dark, showing no recovery on this timescale.

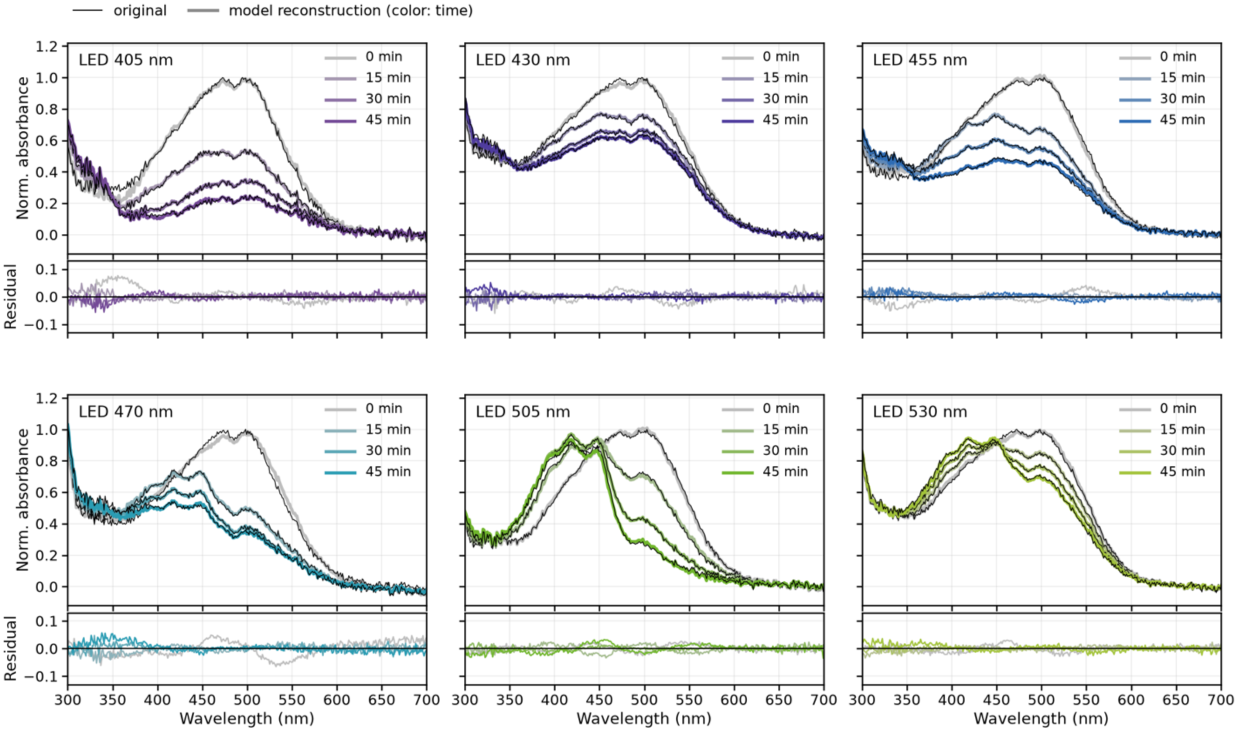


**Fig. S3. The MCR decomposition adequately explains the raw data.** Top of each panel, measured spectra at 0, 15, 30 and 45 min (thin black lines) and MCR reconstructions (colored lines). The bottom of each panel shows the measured minus reconstructed absorbance residuals. For display only, a baseline fitted over 650–800 nm was subtracted from each measured and reconstructed spectrum, and the result was divided by the maximum of the dark spectrum between 450 and 550 nm. Each spectrum is the mean of five acquisitions in two-pixel (approximately 1.2 nm) bins; a different crystal was used for each LED wavelength.

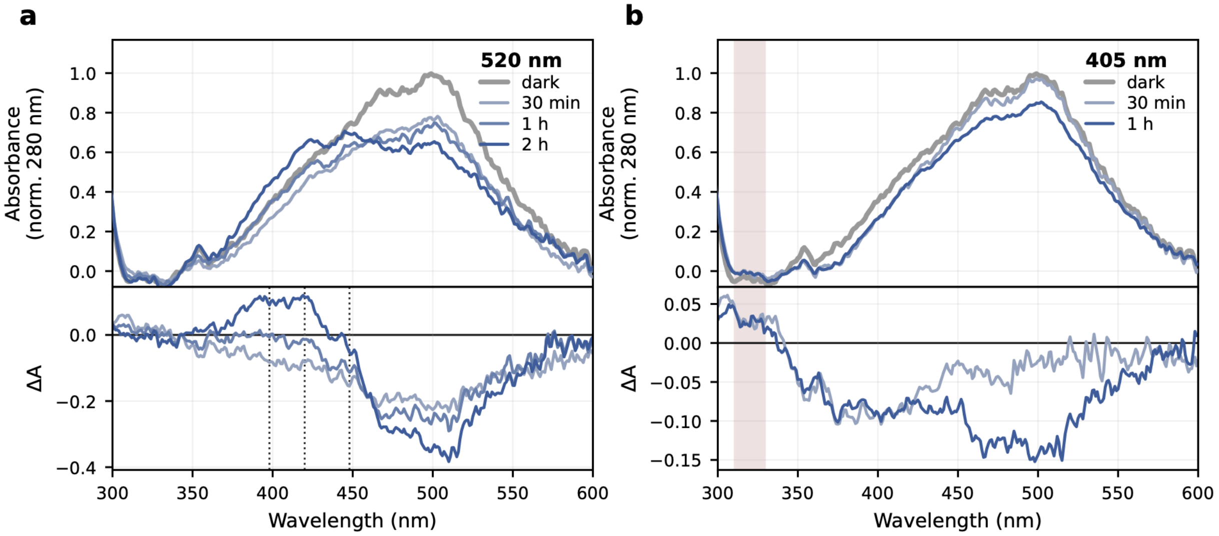


**Fig. S4. Absorption spectra of $OCP_{ECH}$ crystals after X-ray data collection confirming photoproduct formation and comparison of crystalline and solution UV-Vis.** (**A**) Absorption spectra (top) and difference relative to the dark spectrum (bottom) of $OCP_{ECH}$ crystals measured after X-ray data collection following 30 min, 1 h, or 2 h of 520 nm illumination. (**B**) As in (**A**), following 30 min or 1 h of 405 nm illumination. In (**A**) and (**B**), spectra were scatter-corrected, normalized to 280 nm, and averaged across multiple samples. Dotted lines in (**A**) demark 398, 420, and 448 nm, wavelengths there $OCP^Y$ absorbs strongly.

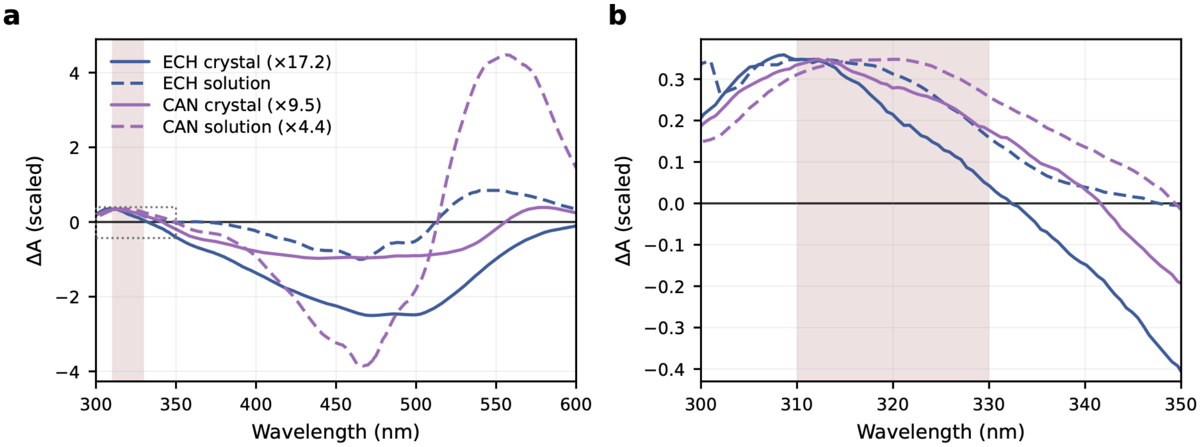


**Fig. S5. A *cis* peak in the near UV is apparent in both crystalline and solution UV-Vis spectra of $OCP_{ECH}$ and $OCP_{CAN}$.** (**A**) Light-minus-dark difference spectra of $OCP_{ECH}$ and $OCP_{CAN}$ in crystals (405 nm, 45 min minus dark; as in Fig. 2B and Fig. S1A) and solution (24°C, continuous illumination; data from (*12*)). (**B**) Enlarged view of the near-UV cis band highlighted in (**A**).

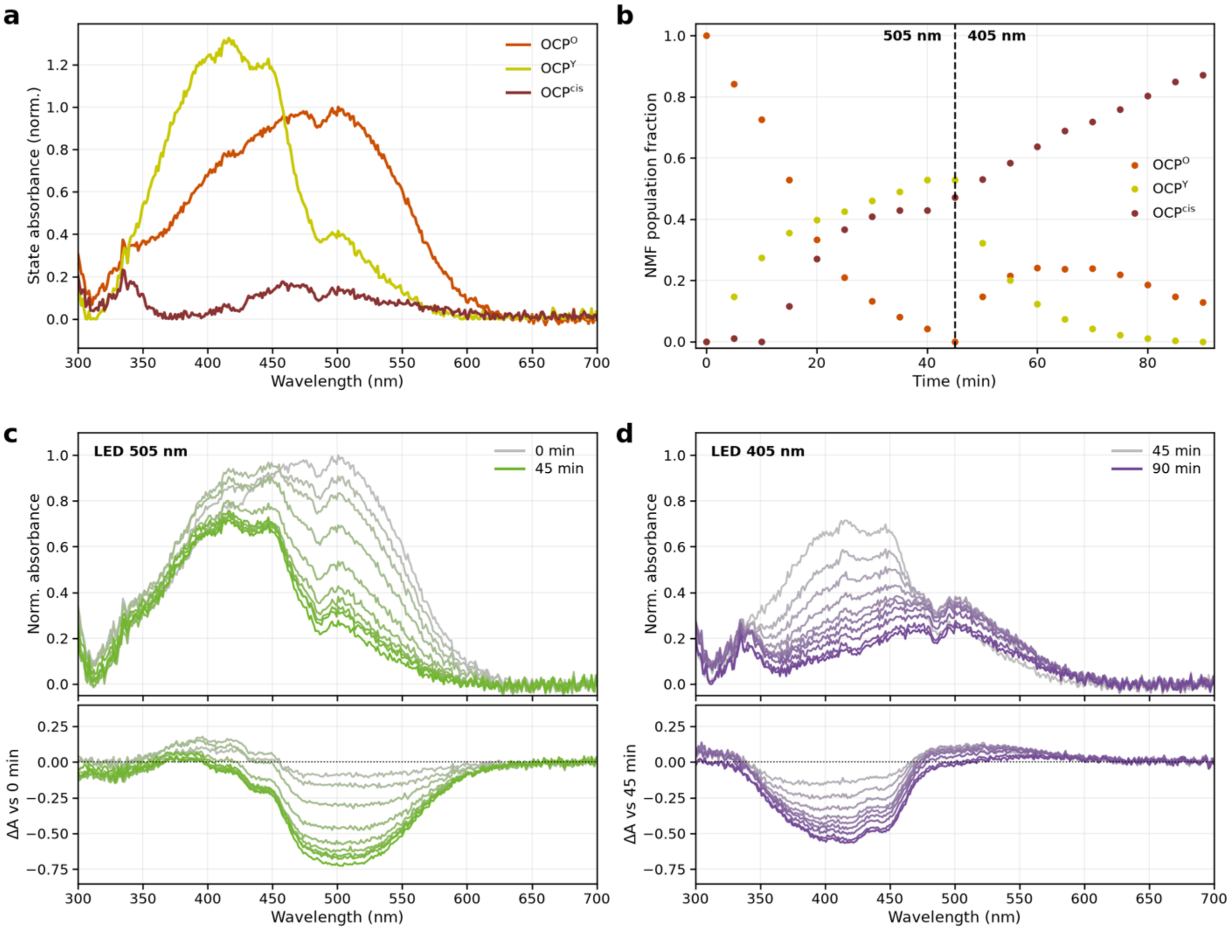



**Fig. S6. Sequential 505 nm and 405 nm illumination demonstrate that $OCP^{Y} \rightarrow OCP^{cis}$ is a photochemical reaction.** (**A**) MCR decomposition yields state spectra from this crystal alone: $OCP^{O}$ was fixed to its corrected measured pre-illumination spectrum; $OCP^{Y}/OCP^{cis}$ were fit across both phases. (**B**) MCR population coefficients fit independently at each measured time. Vertical dashed line, illumination change at 45 min. (**C** and **D**) Absorbance (top) and difference spectra (bottom) during the 505 nm phase (**C**; 0–45 min, differences relative to 0 min) and the 405 nm phase (**D**; 45–90 min, differences relative to 45 min). Shading indicates time.

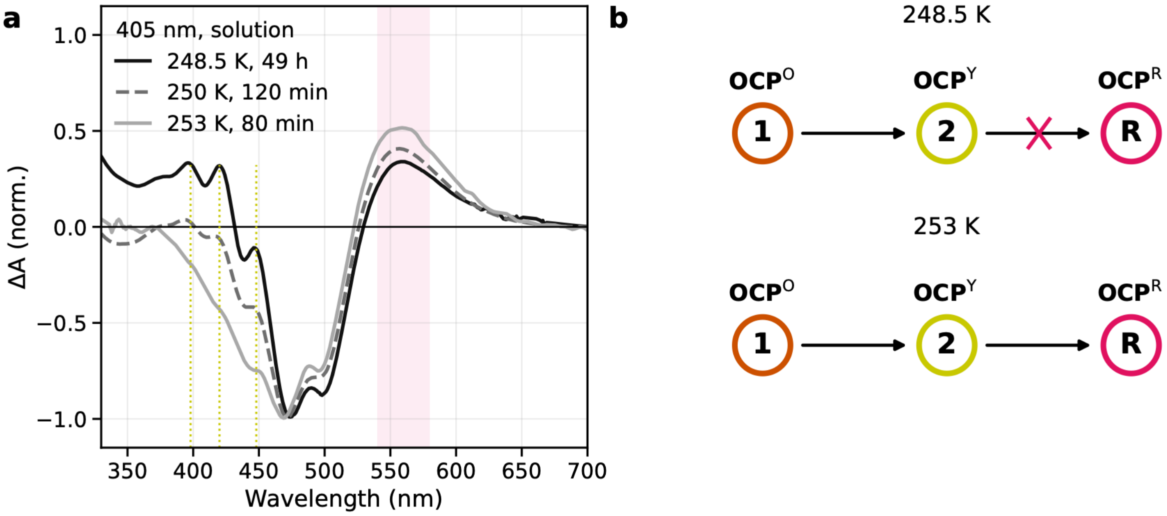


**Fig. S7. $OCP^Y$ does not accumulate in solution above 250 K.** (**A**) Difference spectra after 405 nm illumination at 250 K (49 h), 252 K (120 min) and 253 K (80 min), normalized to the bleach minimum; illumination setups differ (Materials and Methods). Dotted lines, $OCP^Y$ vibronic maxima (398, 420 and 448 nm); shaded band, 540–580 nm. (**B**) Model scheme of the $OCP^O$ (O) → $OCP^Y$ (Y) → $OCP^R$ (R) sequence.

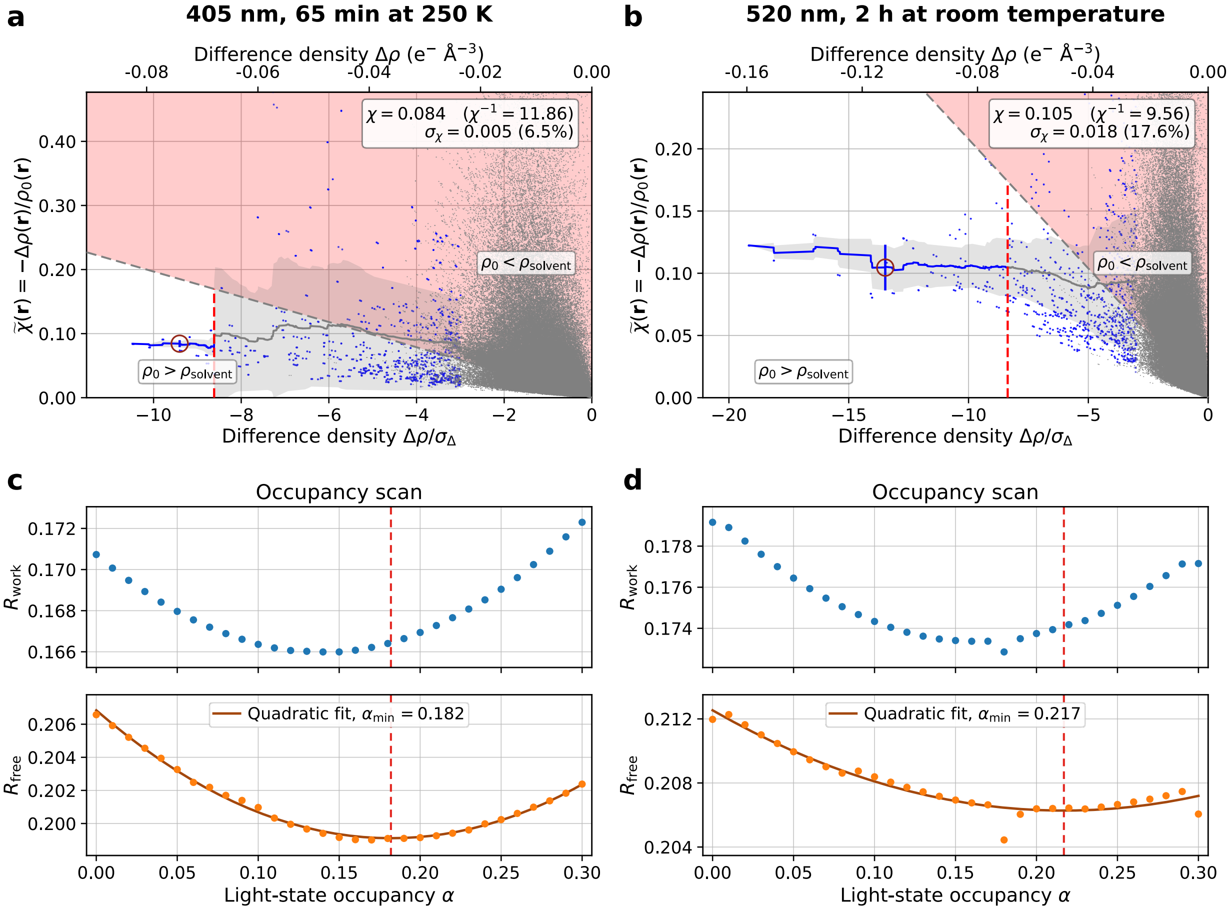



**Fig. S8. Extrapolation factor and light-state occupancy estimation.** (**A** and **B**) Extrapolation factor estimation (*55*): dots show the per-voxel estimates $\tilde{\chi}(r) = -\Delta\rho(r)/\rho_0(r)$. Blue dots mark retained voxels in connected regions $>3$ $Å^3$ at $\Delta\rho \leq -3\sigma$. Grey dots indicate voxels excluded as bulk solvent, small amplitude dark densities $\leq 0.1$ $e^-$ $Å^{-3}$ and voxels near strong positive density. The blue curve and gray band show the cumulative mean $\pm 1$ standard deviation as weaker negative voxels are included. Red shading marks dark density below the solvent-density boundary (0.4 $e^-$ $Å^{-3}$). The red dashed line marks where the cumulative mean plus three standard deviations first exceeds this boundary. The open circle marks the final estimated $\chi$. (**C** and **D**) Combined dark and extrapolated models compared to the measured illuminated amplitudes. Dots show $R_{work}$ (top) and $R_{free}$ (bottom) at each modeled occupancy $\alpha$, while solid curves show unweighted quadratic fits. Vertical dashed lines mark the fitted minima at $\alpha = 0.182$ (405 nm, C) and 0.217 (520 nm, D). We weighted the original dark- and light-state atom occupancies by $1 - \alpha$ and $\alpha$, respectively, and fitted bulk solvent and anisotropic scale with coordinates and displacement parameters fixed.

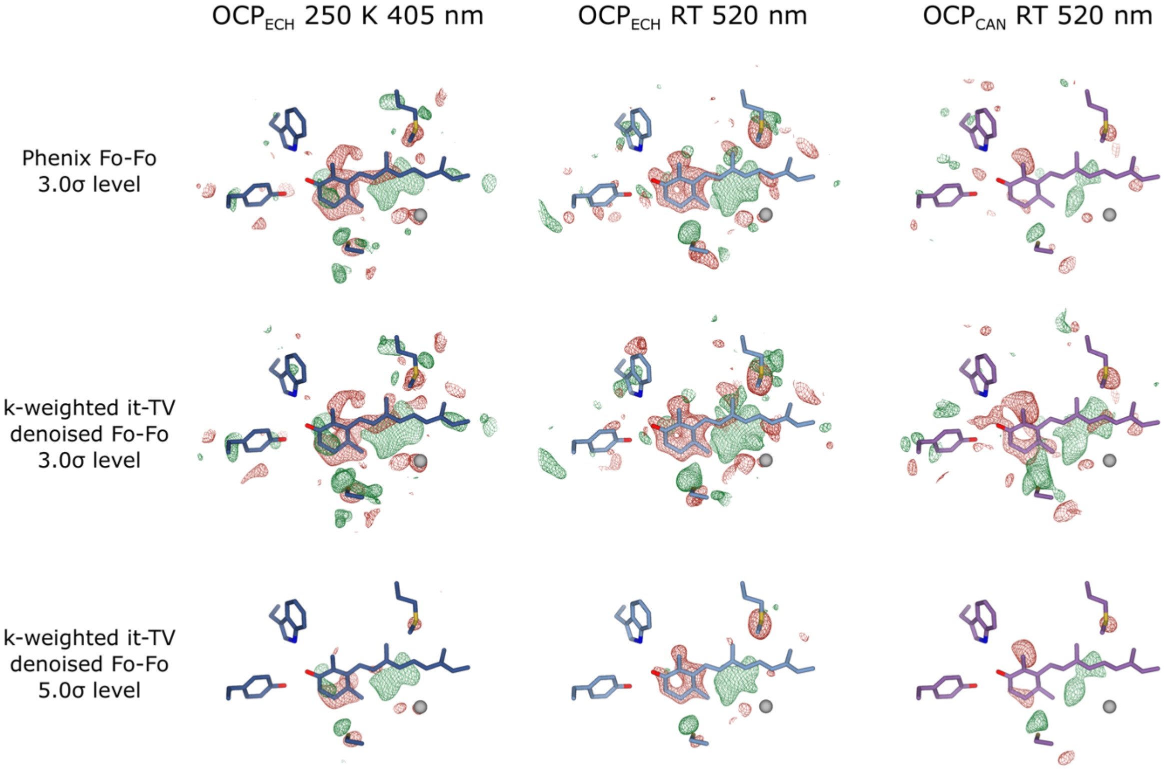


**Fig. S9. Conventional and denoised isomorphous *F*o − *F*o difference maps around the carotenoid.** Columns: $OCP_{ECH}$ cryo-trapped under 405 nm illumination (65 min, 250 K); $OCP_{ECH}$ after 2 h of 520 nm illumination at room temperature; $OCP_{CAN}$ after 2 h of 520 nm illumination at room temperature. Rows: conventional Phenix *F*o − *F*o maps contoured at ±3.0 σ (top); *k*-weighted iterative total-variation (it-TV) denoised *F*o − *F*o maps at ±3.0 σ (middle) and ±5.0 σ (bottom). Maps are shown overlaid with the dark-state model of each dataset (β1 half of the carotenoid, Tyr201, Cys245, Met284 and Trp288; gray sphere, chloride ion) carved within 3.3 Å of the displayed atoms. Green mesh, positive difference density; red mesh, negative difference density.

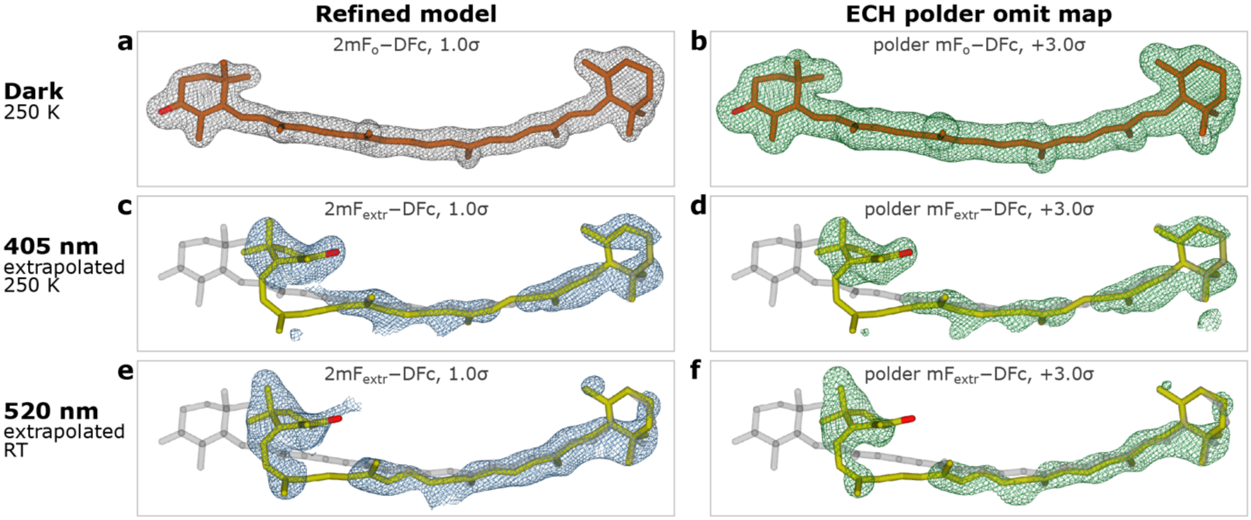


**Fig. S10. Standard $2mF_o - DF_c$ and polder omit maps $OCP_{ECH}^{O}$ and their extrapolated variants for $OCP_{ECH}^{Y}$.** (**A** and **B**) Dark state, 250 K. (**C** and **D**) Extrapolated structure after 405 nm illumination at 250 K. (**E** and **F**) Extrapolated structure after 520 nm illumination at room temperature. (**A**, **C**, and **E**) $2mF_o - DF_c$ (**A**; gray mesh) or $2mF_{extr} - DF_c$ (**C** and **E**; blue mesh) density of the final refined models, contoured at 1.0 σ. (**B**, **D**, and **F**) $OCP_{ECH}^{Y}$ polder omit maps ($mF_o - DF_c$ in **B**; $mF_{extr} - DF_c$ in **D** and **F**; green mesh, positive density, +3.0 σ), calculated with bulk solvent excluded around ECH (Materials and Methods). Echinenone is shown in sticks (carbon: $OCP^{O}$ model, orange; $OCP^{Y}$ model, yellow); in **C** to **F**, echinenone of the corresponding dark-state model is overlaid (transparent gray). Density is shown within 1.6 Å (**A**, **C**, and **E**) or 2.0 Å (**B**, **D**, and **F**) of the echinenone atoms.

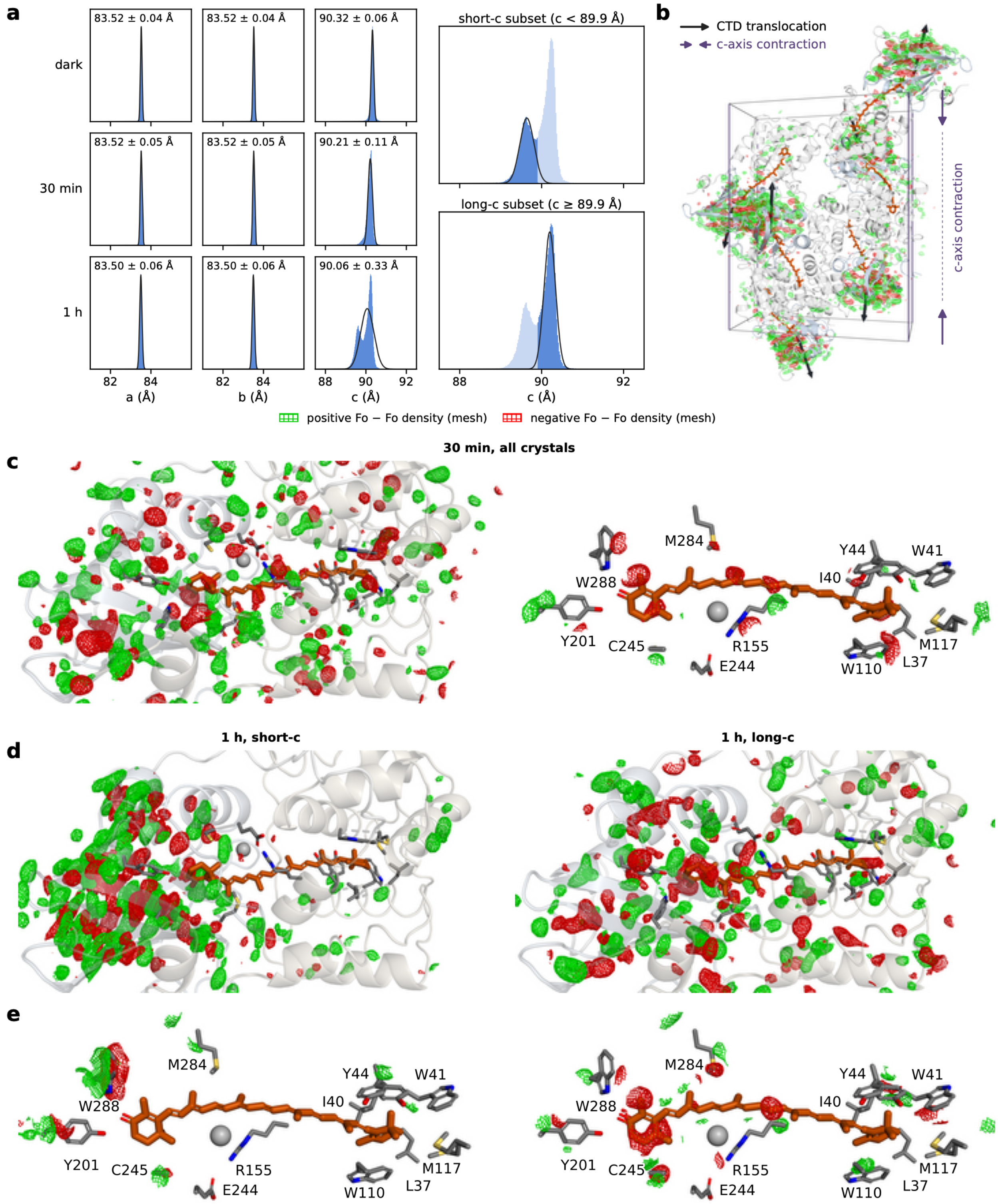


**Fig. S11. Unit-cell parameter distributions and $F_o−F_o$ difference maps of $OCP_{ECH}$ microcrystals illuminated at 405 nm at RT.** (**A**) Distributions of the unit-cell axes of indexed $OCP_{ECH}$ microcrystals in the dark and after 30 min and 1 h of 405 nm illumination at room temperature, along with Gaussian fits reporting the fit mean and standard deviation (**B**) Crystal packing of $OCP_{ECH}$ showing the molecules in and around one unit cell (gray outline), with the $F_o$

$- F_o$ difference density of the 1 h short-c subset against the dark dataset drawn on the dark model. Black arrows indicate the direction of the CTD translocation. Purple arrows show the resulting contraction of the *c* axis (90.3 Å in the dark, 89.6 Å in the short-*c* subset). (**C**) *k*-weighted, it-TV-denoised $F_o - F_o$ difference density after 30 min (all crystals) against the dark dataset: whole protein (within 3 Å of the model) and carotenoid binding pocket (within 1.5 Å of echinenone and the labeled residues) (Materials and Methods). (**D**) *k*-weighted, it-TV-denoised $F_o - F_o$ difference density of the 1 h short-c (left) and long-c (right) subsets against the dark dataset, contoured at ±4.0 σ within 3 Å of the model. (**E**) Carotenoid binding pocket from **D**, contoured at ±3.5 σ as in **C**. All difference maps are k-weighted and it-TV-denoised (Materials and Methods), contoured at ±3.5 σ (positive green, negative red) and shown on the dark model ($OCP_{ECH}$).

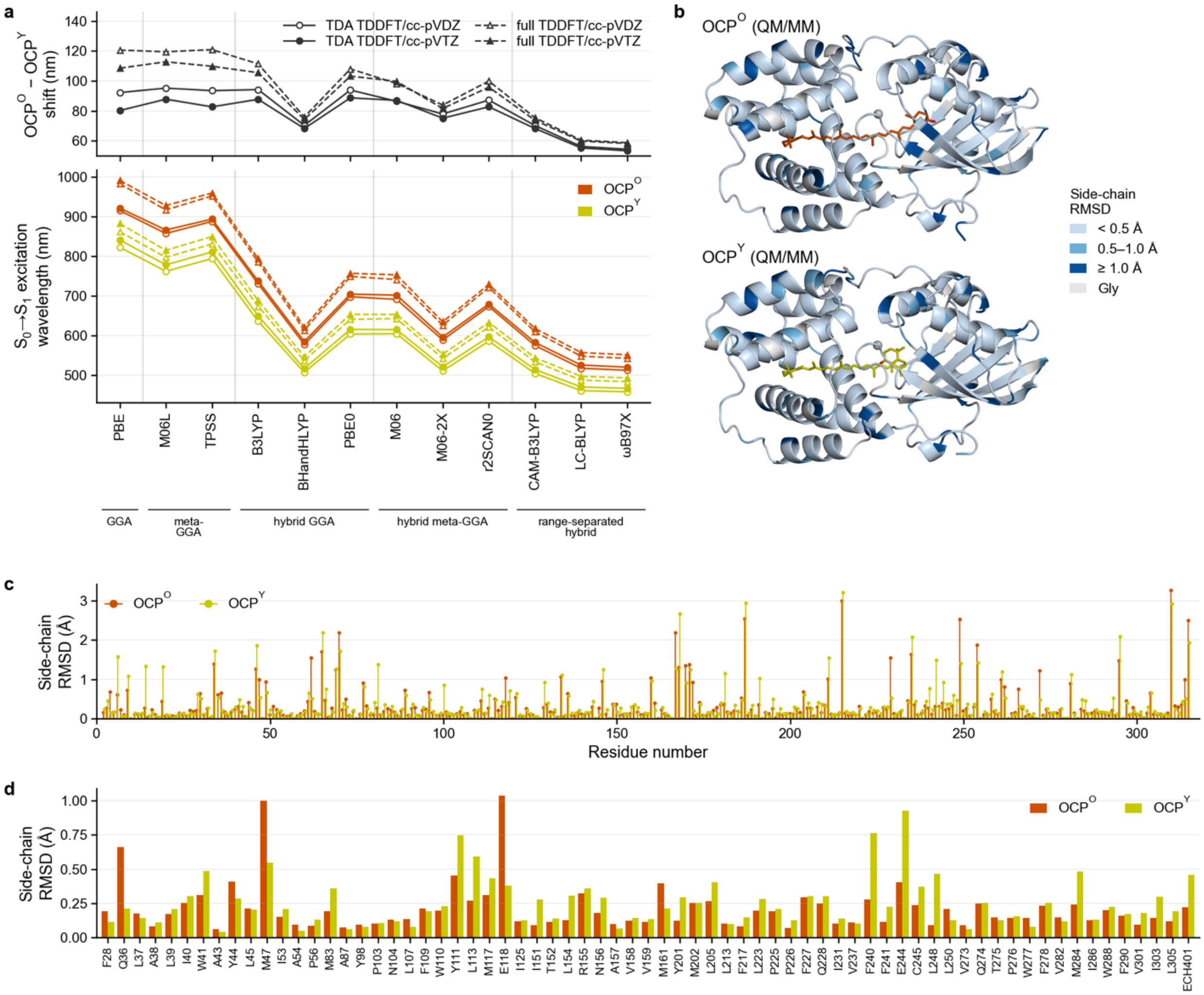


**Fig. S12. Level-of-theory benchmark and side chain deviations between QM/MM-optimized and experimental $OCP^O$ and $OCP^Y$ models.** (**A**) Vertical $S_0 \rightarrow S_1$ excitation wavelengths of $OCP^O$ and $OCP^Y$ (bottom) and the $OCP^O - OCP^Y$ shift (top) for 12 density functionals, grouped by functional class. Calculations used TDA-TDDFT (solid lines) and full TDDFT (dashed lines) with the cc-pVDZ (open symbols) and cc-pVTZ (filled symbols) basis sets. The QM region consisted of ECH, $Cl^-$, Tyr201, Trp288 and Arg155. (**B**) QM/MM-optimized $OCP^O$ (top) and $OCP^Y$ (bottom) models colored by side chain heavy-atom RMSD to the corresponding experimental model (key); glycine is shown in gray. Full-protein RMSD is 0.64 Å ($OCP^O$) and 0.62 Å ($OCP^Y$). (**C**) Side chain RMSD for all residues. (**D**) Side chain RMSD for echinenone and the residues within 8 Å of ECH. In (**B**) to (**D**), RMSD values were calculated after backbone superposition, with glycine excluded.

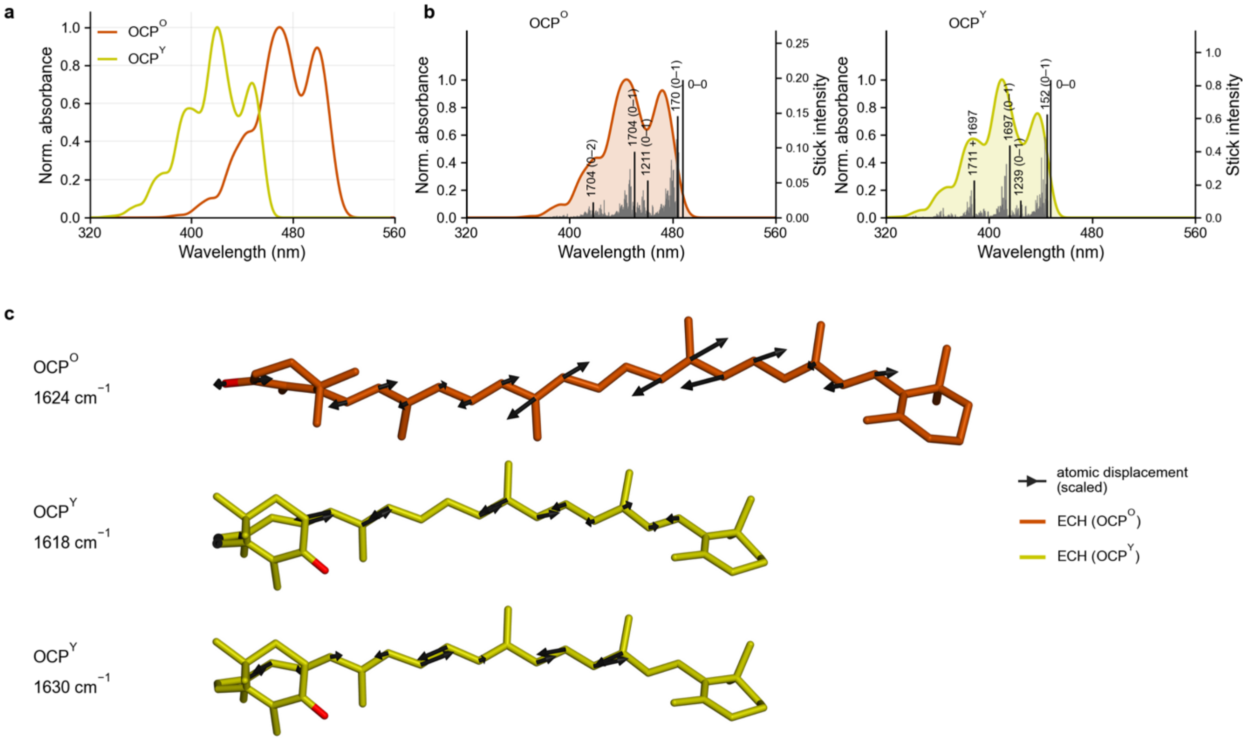


**Fig. S13. Simulated vibronic absorption spectra of $OCP^O$ and $OCP^Y$ and the vibrational modes dominating the vibronic progression.** (**A**) Normalized simulated absorption spectra of $OCP^O$ and $OCP^Y$ (TDA-TDDFT, ωB97X/cc-pVDZ, vertical gradient approximation, Gaussian broadening with half-width at half-maximum of 0.03 eV). To facilitate comparison of the vibronic structure with experiment, the calculated $OCP^O$ and $OCP^Y$ spectra were shifted along the energy axis by −0.14 and −0.06 eV, respectively. (**B**) Unshifted vibronic stick spectra (right axis, black and gray sticks) and their Gaussian-convoluted counterparts (colored lines, left axis) of $OCP^O$ (left) and $OCP^Y$ (right), with 0–0 transitions marked. The gray sticks are transitions in which either a single vibrational mode is excited or they are combination bands, in which two to seven normal modes are excited simultaneously within one electronic transition. The most intense vibrational modes are labeled (unscaled harmonic wavenumbers in $cm^{-1}$ and vibrational quanta). (**C**) Atomic displacements (arrows, scaled) of the vibrational modes that contribute most to the vibronic progression: the 1624 $cm^{-1}$ mode of $OCP^O$ and the 1618 and 1630 $cm^{-1}$ modes of $OCP^Y$ (these wavenumbers are scaled with a factor of 0.953 for the ωB97X/cc-pVDZ method). These are C=C stretching modes of the polyene chain.

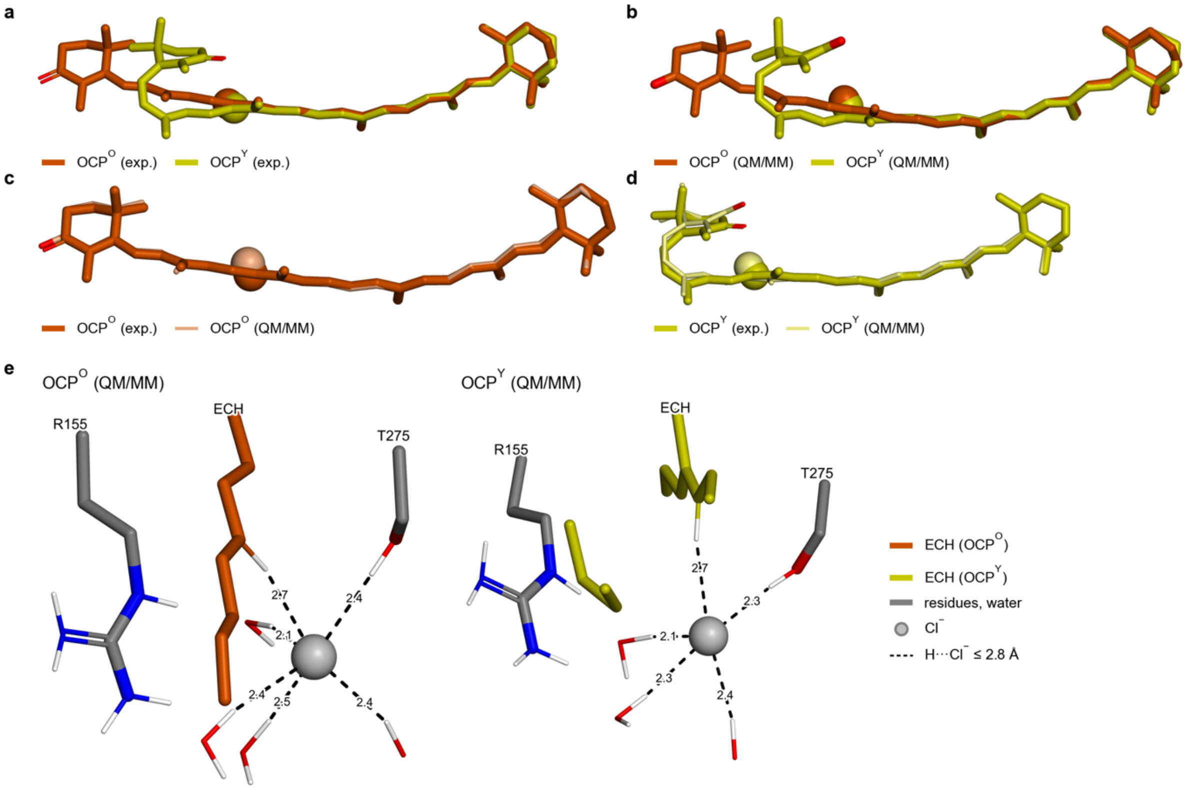


**Fig. S14. Echinenone conformation and chloride-ion position in the input and optimized $OCP^O$ and $OCP^Y$ models.** (**A** to **D**) Echinenone (ECH) and chloride ion (sphere), superposed on the Cα atoms of the experimental $OCP^O$ model: (**A**) experimental $OCP^O$ and $OCP^Y$ models; (**B**) QM/MM-optimized $OCP^O$ and $OCP^Y$ models; (**C**) experimental and QM/MM-optimized $OCP^O$; (**D**) experimental and QM/MM-optimized $OCP^Y$. Chloride displacements are 0.49 Å (**A**), 0.36 Å (**B**), 0.53 Å (**C**) and 0.54 Å (**D**). (**E**) Chloride-binding pocket in the QM/MM-optimized $OCP^O$ (left) and $OCP^Y$ (right) models, showing Arg155, Thr275, water molecules and the adjacent part of echinenone. Dashed lines, $H \cdots Cl^-$ contacts $\leq 2.8$ Å (distances in Å). Interaction energies of $Cl^-$ with these partners are $-132$ kcal $mol^{-1}$ ($OCP^O$) and $-124$ kcal $mol^{-1}$ ($OCP^Y$) (Table S3).

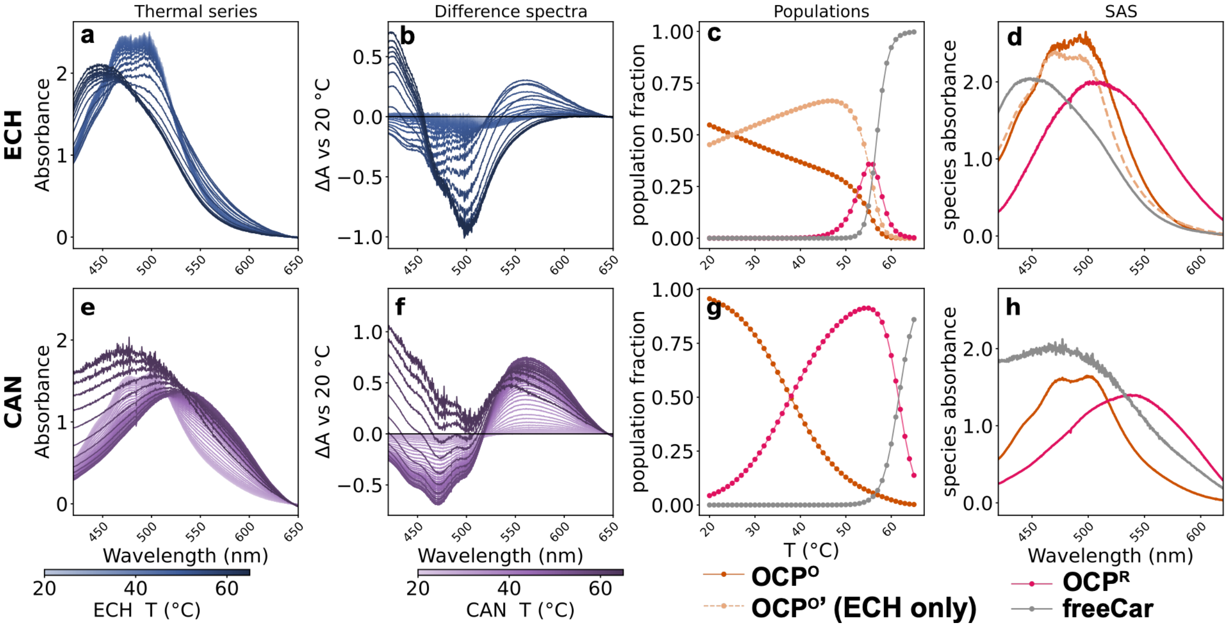


**Fig. S15. Thermal conversion of $OCP_{ECH}$ or $OCP_{CAN}$, followed by UV-Vis absorption.** Samples (30 µM) were heated from 20 to 65°C in 1°C steps. At each temperature the final 8 of ~18 spectra (after equilibration) were median-combined, buffer-subtracted and baseline-corrected (640–650 nm set to zero). For each sample, SVD of the temperature × wavelength matrix showed four (ECH) or three (CAN) significant components. The matrix was then fit globally to a sequential scheme of van't Hoff equilibria, giving the transition temperatures ($T_m$), apparent enthalpies ($\Delta H$), state populations and species-associated spectra (SAS). The schemes were $OCP^{O} \rightarrow OCP^{O'} \rightarrow OCP^{R} \rightarrow$ free carotenoid for ECH and $OCP^{O} \rightarrow OCP^{R} \rightarrow$ free carotenoid for CAN. States are named by their order in the sequence. Errors are standard errors from refitting with one temperature left out at a time. (**A** to **D**) **$OCP_{ECH}$:** absorption spectra at all temperatures (**A**); difference spectra relative to 20°C (**B**); state populations (**C**); SAS (**D**). The last two transitions occur at $T_m \approx$ 50–55°C ($\Delta H = 344 \pm 18$ kJ $mol^{-1}$) and 56.2 ± 0.4°C ($\Delta H = 632 \pm 82$ kJ $mol^{-1}$). The first step ($OCP^{O} \rightarrow OCP^{O'}$) is not well defined and describes a gradual spectral change below ~50°C. $R^2 = 0.9997$. (**E** to **H**) **$OCP_{CAN}$:** the same panels for the three-state fit. $T_{m1}$ = 37.9 ± 0.5°C ($OCP^{O} \rightarrow OCP^{R}$; $\Delta H = 131 \pm 12$ kJ $mol^{-1}$) and $T_{m2}$ = 61.6 ± 0.2°C ($OCP^{R} \rightarrow$ free carotenoid; $\Delta H = 511 \pm 38$ kJ $mol^{-1}$). $R^2 = 0.9989$.

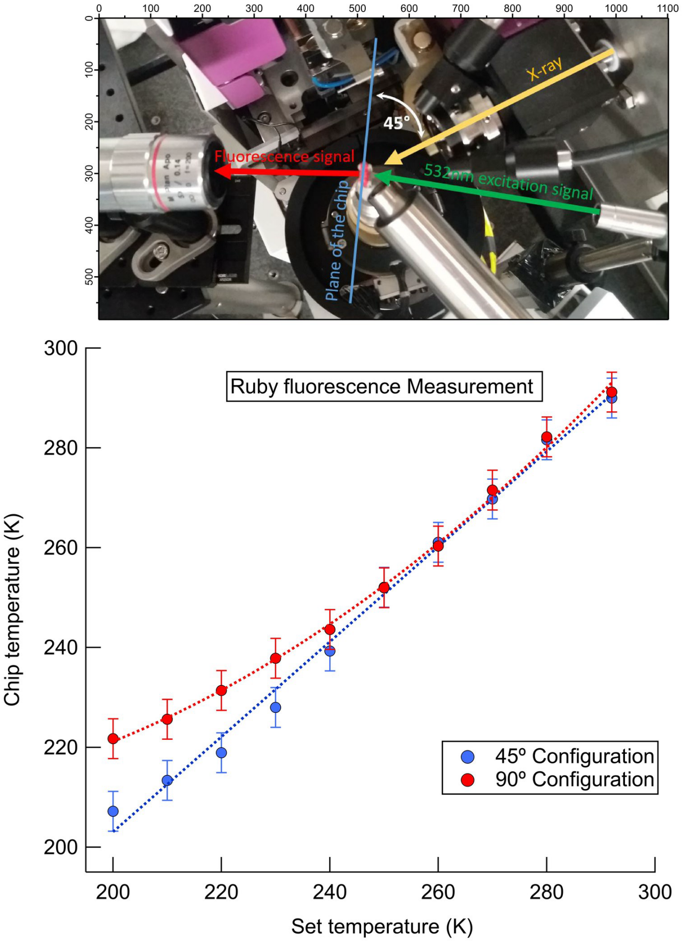



**Fig. S16. Calibration of serial-X chip temperature by ruby fluorescence thermometry.** (Top) elements of the setup used for the ruby fluorescence measurements and their relative orientation. A chip loaded with ruby microcrystals (size range 20–50 µm) was cooled by the cryostream nozzle, shown here at the 45° angle between the chip surface and the cryostream direction that was used during laser illumination. (Bottom) temperature calibration curve, i.e., the measured chip temperature as a function of the cryostream setpoint, for the 45° (blue) and 90° (red) configurations. Dotted lines are guides to the eye and error bars denote ± 4 K (uncertainty was dictated by the sensitivity of the AvaSpec-ULS2048CL-EVO used to collect raw ruby spectra). The calibration is independent of the orientation of the cryostream nozzle down to 250 K; below this temperature, the two configurations diverge and the chip runs progressively warmer than the setpoint.

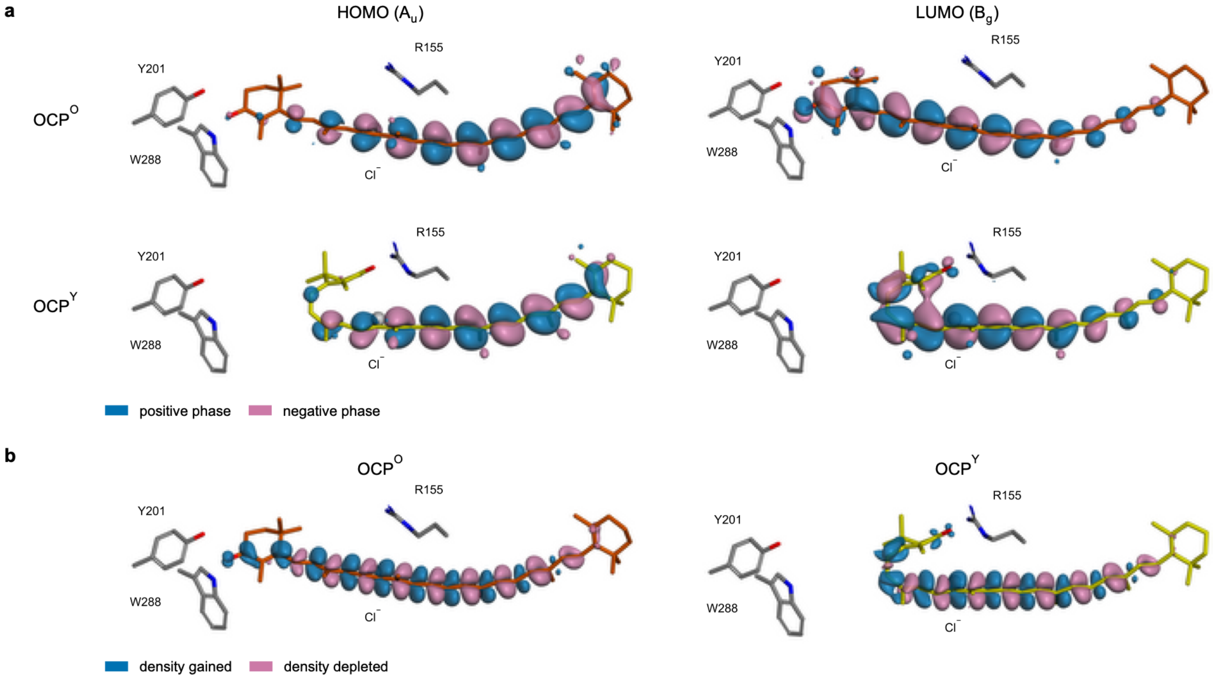


**Fig. S17. Frontier orbitals and excitation-induced density changes of echinenone in $OCP^O$ and $OCP^Y$.** (**A**) Highest occupied (HOMO, $A_u$) and lowest unoccupied (LUMO, $B_g$) molecular orbitals of $OCP^O$ (top) and $OCP^Y$ (bottom), showing positive and negative phases (isovalue ±0.02 a.u.). (**B**) Electron density difference between the first bright excited state and the ground state ($\rho(S_1) - \rho(S_0)$) of $OCP^O$ (left) and $OCP^Y$ (right), showing density gained and depleted on excitation (isovalue ±0.0007 a.u.). In (**A**) and (**B**), the calculations used TDA-TDDFT at the ωB97X/cc-pVDZ level with the QM region echinenone, $Cl^-$, Tyr201, Trp288 and Arg155. Echinenone and the QM-region residues are shown as sticks.

**Table S1.** Serial synchrotron data collection, structure refinement and whole-model fits to the illuminated data.

| | **$OCP_{ECH}$, 405 nm, 250 K** | | | **$OCP_{ECH}$, 520 nm, RT** | | | **$OCP_{CAN}$, RT** |
|---|---|---|---|---|---|---|---|
| | Dark | Illuminated ($\alpha = 0.182$) | Extrapolated | Dark | Illuminated ($\alpha = 0.217$) | Extrapolated | Dark |
| **Data collection** | | | | | | | |
| Wavelength (Å) | 0.9544 | 0.9544 | – | 0.9793 | 0.9793 | – | 0.9793 |
| Resolution range (Å) | 33.41–1.58 (1.61–1.58) | 72.02–1.68 (1.72–1.68) | 33.41–1.68 (1.72–1.68) | 38.26–1.60 (1.63–1.60) | 38.26–1.80 (1.85–1.80) | 38.26–1.80 (1.85–1.80) | 38.23–1.80 (1.85–1.80) |
| Space group | $P3_221$ | $P3_221$ | $P3_221$ | $P3_221$ | $P3_221$ | $P3_221$ | $P3_221$ |
| *a*, *b*, *c* (Å) | 83.16, 83.16, 89.50 | 83.16, 83.16, 89.50 | 83.16, 83.16, 89.50 | 83.43, 83.43, 90.21 | 83.43, 83.43, 90.21 | 83.43, 83.43, 90.21 | 83.28, 83.28, 90.18 |
| α, β, γ (°) | 90, 90, 120 | 90, 90, 120 | 90, 90, 120 | 90, 90, 120 | 90, 90, 120 | 90, 90, 120 | 90, 90, 120 |
| Indexed crystals | 130,546 | 160,548 | – | 216,091 | 60,940 | – | 81,392 |
| Unique reflections | 49,466 (2,880) | 41,239 (2,724) | 41,183 (2,709) | 48,308 (2,799) | 34,130 (2,814) | 34,124 (2,813) | 33,990 (2,810) |
| Multiplicity | 2651.9 (1342.5) | 3489.1 (2448.9) | – | 2224.2 (1439.5) | 832.4 (588.1) | – | 780.3 (549.1) |
| Completeness (%) | 99.98 (99.93) | 99.96 (99.82) | 99.84 (99.27) | 99.95 (99.61) | 100.00 (99.96) | 99.98 (99.93) | 100.00 (100.00) |
| Mean $I/\sigma(I)$ | 10.41 (0.54) | 12.40 (0.88) | – | 10.39 (0.27) | 7.61 (0.74) | – | 7.69 (0.99) |
| Wilson *B*-factor ($Å^2$) | 37.33 | 38.93 | 25.36 | 40.69 | 42.46 | 31.68 | 34.77 |
| $R_{split}$ (%) | 5.48 (95.84) | 4.91 (94.17) | – | 4.36 (105.17) | 8.70 (74.70) | – | 9.62 (67.90) |
| $CC_{1/2}$ | 0.997 (0.461) | 0.997 (0.438) | – | 0.998 (0.553) | 0.990 (0.565) | – | 0.988 (0.499) |
| CC* | 0.999 (0.794) | 0.999 (0.781) | – | 0.999 (0.844) | 0.997 (0.850) | – | 0.997 (0.816) |
| **Model refinement or fit** | | | | | | | |
| Reflections used in model fit | 49,466 (2,880) | 41,239 (2,724) | 41,183 (2,709) | 48,308 (2,799) | 34,130 (2,814) | 34,124 (2,813) | 33,990 (2,810) |
| Reflections used for $R_{free}$ | 2,428 (107) | 2,095 (134) | 2,050 (130) | 2,372 (97) | 1,722 (157) | 1,683 (154) | 1,717 (158) |
| $R_{work}$ | 0.1657 (0.3853) | 0.1664 (0.3434) | 0.3898 (0.6912) | 0.1663 (0.3868) | 0.1741 (0.5013) | 0.3797 (0.6127) | 0.1753 (0.3880) |
| $R_{free}$ | 0.1919 (0.3872) | 0.1991 (0.3489) | 0.4584 (0.8117) | 0.2002 (0.4201) | 0.2064 (0.4681) | 0.4490 (0.5929) | 0.2126 (0.4258) |
| Non-hydrogen atoms | 2,816 | 5,543 | 2,727 | 2,792 | 5,501 | 2,709 | 2,764 |
| Protein | 2,556 | 5,112 | 2,556 | 2,556 | 5,087 | 2,531 | 2,498 |
| Ligands | 42 | 84 | 42 | 42 | 84 | 42 | 43 |
| Solvent | 218 | 347 | 129 | 194 | 330 | 136 | 223 |
| Protein residues | 315 | 630 | 315 | 315 | 629 | 314 | 315 |
| RMS deviation, bonds (Å) | 0.011 | – | 0.009 | 0.012 | – | 0.004 | 0.008 |
| RMS deviation, angles (°) | 1.14 | – | 0.94 | 1.16 | – | 0.63 | 0.93 |
| Ramachandran favored (%) | 98.72 | – | 98.72 | 98.72 | – | 99.04 | 99.68 |
| Ramachandran allowed (%) | 1.28 | – | 1.28 | 1.28 | – | 0.96 | 0.32 |
| Ramachandran outliers (%) | 0.00 | – | 0.00 | 0.00 | – | 0.00 | 0.00 |
| Rotamer outliers (%) | 1.49 | – | 1.12 | 1.12 | – | 3.01 | 2.30 |
| Clashscore | 1.74 | – | 4.26 | 2.52 | – | 3.32 | 1.58 |
| Average *B*-factor ($Å^2$) | 49.40 | 53.04 | 56.80 | 58.26 | 58.43 | 58.60 | 41.48 |
| Protein | 48.90 | 52.89 | 56.87 | 57.74 | 58.15 | 58.56 | 40.64 |
| Ligands | 38.46 | 52.14 | 65.81 | 47.10 | 53.67 | 60.23 | 31.46 |
| Solvent | 57.35 | 55.48 | 52.33 | 67.53 | 63.92 | 58.77 | 52.80 |

Values in parentheses are for the highest-resolution shell. Serial diffraction data were collected at MicroMAX (MAX IV Laboratory). Dark indicates the dark-state model refined against the dark data. Illuminated indicates the combined extrapolated and dark model evaluated at the occupancy estimated in Fig. S8, C and D. Atom and residue counts sum both states, while mean B values are unweighted averages over the atoms in both states. Extrapolated indicates the light-state model refined against the extrapolated amplitudes; data-collection rows other than resolution, reflections, completeness and Wilson *B* do not apply.

**Table S2.** Vertical excitation energies in eV (wavelengths in nm) and corresponding spectral shifts in eV (nm) for the bright $S_0 \rightarrow S_1$ transition for various molecular and computational models.

| **Model** | **QM region** | **Excitation energies/eV (wavelength/nm)** | | **Hypsochromic energy shift/eV (wavelength shift/nm)** |
|---|---|---|---|---|
| | | **$OCP^O$** | **$OCP^Y$** | |
| Full Protein | ECH-$Cl^-$-Y201-W288-R155 | 2.42 (512.6) | 2.71 (458.3) | 0.29 (54.3) |
| Gas phase (Protein)[a] | ECH | 2.67 (464.5) | 2.83 (438.1) | 0.16 (26.4) |
| Gas phase (Optimized)[b] | ECH | 2.82 (438.9) | 2.95 (420.0) | 0.13 (18.9) |
| Y201F | ECH-Cl–-F201-W288-R155 | 2.48 (500.8) | 2.71 (457.8) | 0.23 (43.0) |
| W288F | ECH-Cl–-Y201-F288-R155 | 2.47 (501.6) | 2.71 (457.8) | 0.24 (43.8) |
| Y201F-W288F | ECH-Cl–-F201-F288-R155 | 2.52 (491.8) | 2.71 (457.4) | 0.19 (34.4) |
| R155L | ECH-Cl–-Y201-W288-L155 | 2.41 (515.1) | 2.78 (446.5) | 0.37 (68.6) |
| R155L $Cl^- \rightarrow H_2O$[c] | ECH-$H_2O$-Y201-W288-L155 | 2.31 (536.0) | 2.64 (469.8) | 0.33 (66.2) |
| Full protein $Cl^- \rightarrow H_2O$[c] | ECH-$H_2O$-Y201-W288-R155 | 2.22 (559.5) | 2.46 (504.2) | 0.24 (55.3) |
| Full Protein | ECH-Y201-W288-R155 | 2.42 (512.8) | 2.71 (458.5) | 0.29 (54.3) |

[a]Calculations done on the carotenoid in the gas phase, retaining its conformation as in the protein environment. [b]Calculations done on the optimized conformation of the carotenoid in the gas phase. [c]$Cl^- \rightarrow H_2O$ indicates replacement of the chloride ion by a water molecule in the respective protein model.

**Table S3.** Intermolecular interaction energies ($E_{Int}$) and their components, namely electrostatic ($E_{Elec}$), polarization ($E_{Pol}$), exchange-repulsion ($E_{Pauli-rep}$), dispersion ($E_{Disp}$), and charge transfer ($E_{CT}$) calculated using ALMO-EDA2 at the B3LYP-D3(BJ)/cc-pVTZ level of theory. All values are in kcal/mol.

| Structure | Fragments | $E_{Elec}$ | $E_{Pol}$ | $E_{Pauli-rep}$ | $E_{Disp}$ | $E_{CT}$ | $E_{Int}$ |
|---|---|---|---|---|---|---|---|
| $OCP^O$ | $Cl^-$, Arg155 | −66.26 | −2.27 | 0.21 | −0.43 | −2.55 | −71.29 |
| | $Cl^-$, ECH | −12.08 | −9.99 | 8.46 | −2.21 | −2.15 | −17.96 |
| | $Cl^-$, Thr275 | −16.46 | −3.68 | 9.98 | −1.61 | −2.95 | −14.72 |
| | $Cl^-$, wat46 | −27.48 | −3.52 | 22.39 | −2.27 | −4.52 | −15.4 |
| | $Cl^-$, wat23 | −18.76 | −2.4 | 10.08 | −1.43 | −2.56 | −15.06 |
| | $Cl^-$, wat41 | −18.43 | −2.33 | 10.02 | −1.43 | −2.39 | −14.56 |
| | $Cl^-$, wat16 | −16.44 | −2.35 | 10.02 | −1.41 | −2.62 | −12.8 |
| | {$Cl^-$}, {ECH, Thr275, Arg155, wat16,23,41,46} | −167.01 | −22.24 | 76.46 | −10.8 | −8.68 | −132.26 |
| $OCP^Y$ | $Cl^-$, Arg155 | −66.41 | −2.29 | 0.2 | −0.4 | −3.11 | −72.01 |
| | $Cl^-$, ECH | −11.82 | −10.96 | 9.6 | −2.93 | −2.13 | −18.23 |
| | $Cl^-$, Thr275 | −21.8 | −4.51 | 15.88 | −2.13 | −4.04 | −16.6 |
| | $Cl^-$, wat46 | −28.85 | −3.71 | 24.37 | −2.38 | −4.86 | −15.43 |
| | $Cl^-$, wat41 | −22.15 | −2.78 | 14.14 | −1.73 | −3.15 | −15.68 |
| | $Cl^-$, wat16 | −18.7 | −2.61 | 12.27 | −1.59 | −3.06 | −13.69 |
| | {$Cl^-$}, {ECH, Thr275, Arg155, wat16,41,46} | −161.23 | −22.61 | 81.1 | −11.1 | −9.79 | −123.64 |

**Table S4.** Effective rate constants fit to MCR populations of the single-color TR-*ic*OS experiments.

| LED (nm) | $k_{12}$ ± SE ($min^{-1}$) | $k_{23}$ ± SE ($min^{-1}$) |
| --- | --- | --- |
| ECH | | |
| 405 | 0.0423 ± 0.00164 | 1.03 ± 0.627 |
| 430 | 0.0137 ± 0.000839 | 0.311 ± 0.142 |
| 455 | 0.0274 ± 0.00217 | 0.119 ± 0.0258 |
| 470 | 0.049 ± 0.00496 | 0.0629 ± 0.00928 |
| 505 | 0.0478 ± 0.00388 | 0.024 ± 0.003 |
| 530 | 0.013 ± 0.000494 | 0.0276 ± 0.00277 |
| CAN | | |
| 405 | 0.027 ± 0.00336 | 0.0818 ± 0.0222 |
| 430 | 0.0367 ± 0.00316 | 0.058 ± 0.00834 |
| 455 | 0.0344 ± 0.00258 | 0.0443 ± 0.00553 |
| 470 | 0.0128 ± 0.000414 | 0.016 ± 0.00182 |
| 505 | 0.0147 ± 0.00051 | 0.00615 ± 0.00154 |
| 530 | 0.0145 ± 0.000977 | 0.0212 ± 0.00412 |

Values are best fits ± conditional standard error.
